# Large Language Model Agents with Adaptive Expert Context for Extracting Cyclic Peptide Structures and Properties

**DOI:** 10.64898/2026.12.14.774042

**Authors:** Yigang Chen, Xiao Ding, Feng Ren, Alex Zhavoronkov, Xiaoyu Ding

**Author notes:** Correspondence (Xiaoyu Ding). Code & data: https://github.com/Yigang-Chen/CycPerm-Extract.

## Abstract

Large language model agents could extract cyclic peptide structures and their measured properties from documents. In journal articles, a rich but varied source, assigning a value to its complete structure often requires reading a drawing, a sequence and a substitution table together. Error feedback shows an evolving agent where an output is wrong, not how the source should have been read. We examined this limit on a 54-article CycPeptMPDB benchmark. Within four rounds on the evaluation set, error-driven self-evolution extracted 95% of permeability values and 99% of machine-readable structures correctly, but stalled at about half for structures interpreted from documents, and further workflow refinement did not move it. Expert-Guided Adaptive Context closes this gap: an expert’s explanations of errors in seven articles are condensed into eight short procedural rules, and the agent gives each article only those that fit its evidence. Compared with workflow refinement using the same models, the expert-guided branch raised accuracy on these structures to 90%, including on articles the expert had not reviewed, and in a controlled re-run, a rule acted as a criterion for choosing among the model’s candidates. On ten new articles, the final pipeline extracted 97% of structures correctly; it extended to solubility and, with two further rules, to stability data. Verifying the benchmark against its sources exposed errors in 119 CycPeptMPDB entries; most structure errors kept the molecular formula and recurred across series, like the misreadings the rules correct. Here, error feedback supported locating and transcribing data; expert guidance helped interpret structures.

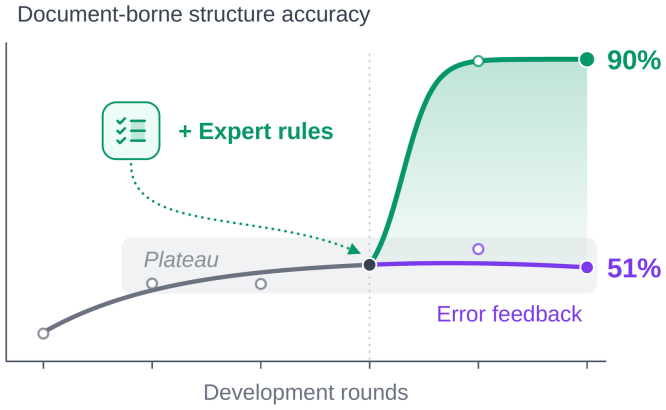

## 1 Introduction

Macrocyclic peptides can bind large, flat protein surfaces that small molecules rarely address, including those of intracellular targets.^1,2^ Cyclic peptide drugs have been approved steadily for two decades,^3^ and in 2026 two orally administered macrocyclic peptides were approved: icotrokinra, an interleukin-23 receptor antagonist, and enlicitide, a PCSK9 inhibitor.^4,5^ The passive membrane permeability of cyclic peptides, however, is usually low,^6^ and it depends on structural details such as the pattern of backbone N-methylation, the configuration of individual stereocenters and the intramolecular hydrogen bonds that let a macrocycle change conformation between water and the membrane.^7–9^ Designing permeable cyclic peptides and predicting their permeability therefore require permeability data linked to complete, stereochemically exact structures.^10^

CycPeptMPDB collected such data, mostly from journal articles, by manual curation ^11^ and has become the standard source of training data for permeability predictors.^12–14^ Manual curation is slow to extend, and errors in public chemical databases are common and propagate into the models trained on them. ^15,16^ Automated extraction could keep such a database current. Patents report many compounds in fairly standardized formats; journal articles describe cyclic peptides more inventively and in more varied forms, and they report more of the experimental context, which makes their data more valuable for further analysis but harder to extract. In cyclic peptide articles, the difficult part is the structure. Most articles do not give structures in machine-readable form; they must be read from chemical drawings, from sequences written with non-natural residues and N-methylation marks, or from a shared scaffold combined with a table of substitutions. The typical misreadings, such as a reversed amide bond, a misassigned stereocenter or an N-methyl group on the wrong residue, leave the molecular formula unchanged, so a formula or mass check accepts them.

Text mining and, more recently, LLMs extract chemical data from text and tables.^17–20^ Optical chemical structure recognition (OCSR) is now accurate on single-molecule drawings,^21^ and systems that combine it with LLMs link measured activities to structures.^22–24^ LLM extraction with OCSR has also been used to compile permeability data for PROTACs.^25^ Recognizing a drawing, however, does not establish which structure belongs to a measured compound. In a cyclic peptide article, that assignment often requires a residue sequence and a row of substitutions as well as the drawing.

A natural way to build an extraction system for such a task is to let it improve from its own errors. LLM systems can optimize their prompts from feedback, ^26–28^ accumulate experience in their context ^29–31^ and redesign their own workflows.^32,33^ In structure extraction, a mismatch with a reference identifies a wrong assignment without explaining how the source should have been read, and LLMs rarely correct their reasoning without such an explanation. ^34^ Written guidelines can supply what such feedback lacks and improve LLM extraction, ^35^ but irrelevant context can degrade performance.^36^ It has not been tested at which stage of self-improvement such guidance becomes necessary, how an expert can supply it, and whether it should reach every input or only those it fits.

Here we test how far error-driven self-evolution goes on the extraction of cyclic peptide permeability data and structures, and what expert knowledge adds beyond that point. On a benchmark built from the 54 journal articles of CycPeptMPDB, whose curated records provide reference answers, error feedback brought the locating and transcription of permeability values and of machine-readable structures to high accuracy within four rounds, but structures that had to be interpreted from documents stalled at about half correct, and further workflow refinement returned more structures without raising overall accuracy. We then introduced Expert-Guided Adaptive Context, which selects for each article among eight short procedural rules derived from expert review of seven articles. From the same starting point and with the same models, this expert-guided branch raised document-borne structures to 90% correct, including on articles the expert had not reviewed, and selecting rules per article worked better than giving every article all of them. In a controlled re-run of one rule, the correct structure was already among the model’s candidates, and the rule supplied the criterion for choosing it. The final pipeline carried over to new permeability articles and to solubility data, stability data required two further rules, and verifying the benchmark against its sources corrected 119 CycPeptMPDB entries, most of whose structure errors keep the molecular formula and recur across a compound series.

## 2 Methods

### 2.1 Task and Benchmark

#### Task

Given an article and its Supporting Information (SI), the system links the complete structure of each measured cyclic peptide, as an isomeric SMILES string, to its reported membrane permeability values, each with its assay and unit (Figure 1a). Linear peptides and other non-cyclic comparators are out of scope.

**Figure 1.**
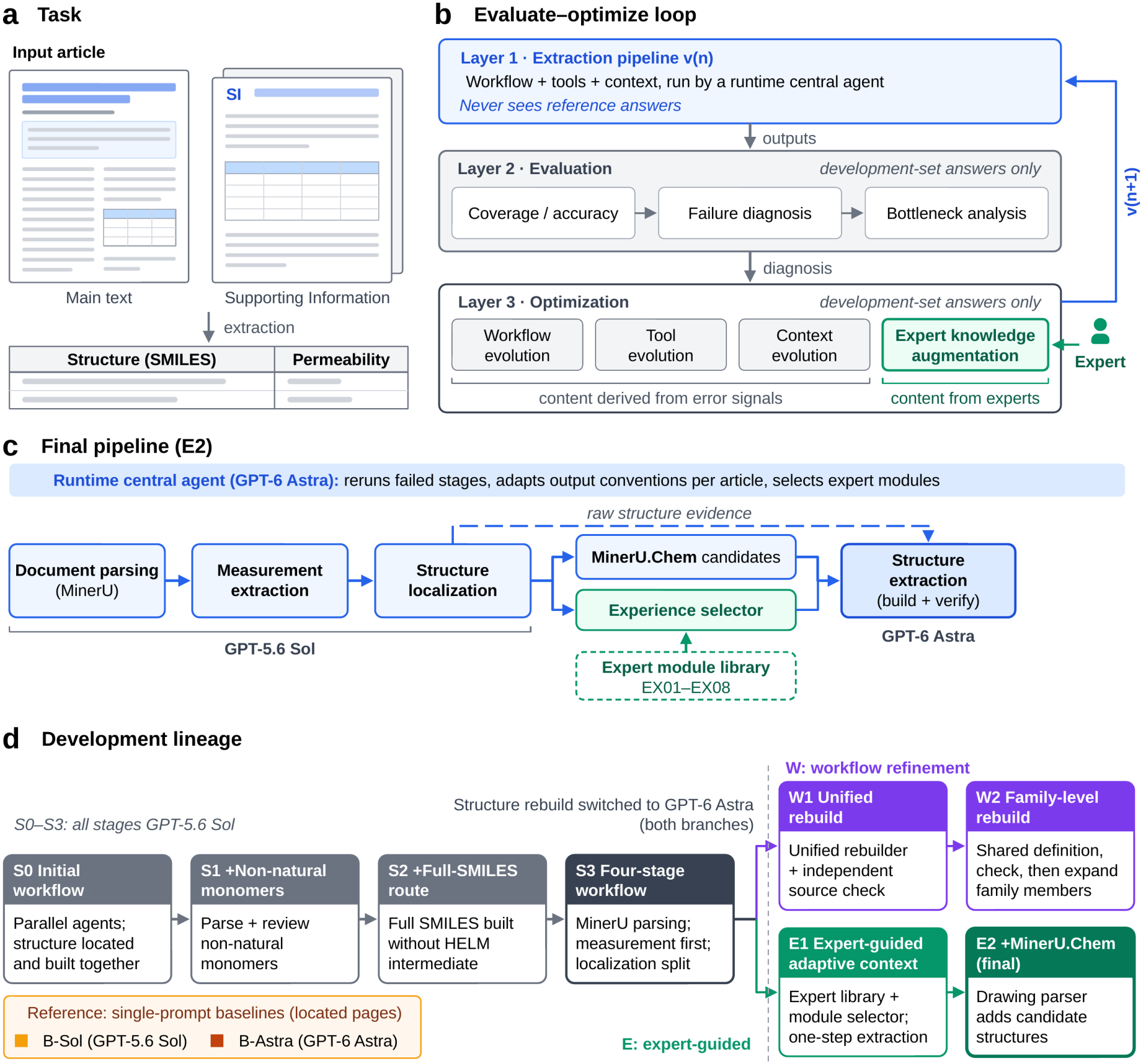
System and development protocol. **(a)** Extraction task. **(b)** Evaluation–optimization loop; the pipeline runs without reference answers, and the evaluation and optimization modules use development-set answers only. **(c)** Final pipeline (E2). **(d)** Development lineage and compared configurations (SI Section S2).

#### Benchmark

The benchmark comprises the 54 journal articles among the sources of CycPeptMPDB,^11^ with 7,214 structure entries and 7,628 permeability values. The reference answers are the CycPeptMPDB records of these articles. Whenever the system output and the database disagreed, senior medicinal chemists checked the entry against the source article and corrected the reference where the database was wrong (Section 3.6). Articles differ mainly in the form in which they give their structures (the carrier). Native-table articles (14) supply structures in machine-readable form, for example as SMILES in a tabular SI file. In document articles (40), structures must be read from the text, the SI or chemical drawings, often through sequence notation or a shared scaffold with a substitution table. We refer to the structures of the two classes as native-table and document-borne structures.

#### Development and evaluation sets

The articles were split at random, stratified by carrier, into a development set of 24 articles (5,150 structure entries) and an evaluation set of 30 articles (8 native-table and 22 document articles; 2,064 structure entries and 2,232 permeability values). The per-article list is given in SI Section S1. All results are for the evaluation set unless stated otherwise.

### 2.2 Extraction Pipeline

#### Stages

The final pipeline (E2; Figure 1c) runs four stages in sequence. (i) Document parsing converts PDF files into text, tables and figure images with MinerU.^37^ (ii) Measurement extraction locates, extracts and normalizes the permeability data and thereby establishes the set of measured compounds, with their original labels and table rows, before any structure is built. (iii) Structure localization finds, for every measured compound, the evidence that defines its structure: a table row, a drawing, a sequence or a series template. (iv) Structure extraction reconstructs every structure from that evidence. For this stage, chemical drawings are parsed with MinerU.Chem, ^38^ and the resulting SMILES are passed to the model as unverified candidates together with the original figure panels.

#### Structure recipe

The structure stage returns an executable recipe for a compound series instead of one SMILES string per compound. The recipe specifies fragments with attachment points, the direction of the bonds that join them and the table columns that define the substituent at each position, and it allows exceptions for individual members. A program expands the recipe into one structure per member and keeps a link to its source row (SI Section S3.1).

#### Context, central agent and models

The prompt of each stage has two layers that evolve during development: execution rules with the output contract, and general procedures and experience, such as fixing the target form and the original member first, or leaving stereochemistry unspecified where the source does not specify it. The structure stage has a third layer, the expert modules selected for the article (Section 2.4). A central agent runs the pipeline, reruns a stage whose output is incomplete and adapts the output conventions to an unusual article; it never sees reference answers. Two OpenAI models were used. In the final pipeline, structure extraction and the central agent used GPT-6 Astra and the other stages GPT-5.6 Sol (SI Section S2.2).

### 2.3 Evaluation–Optimization Loop and Development Lineage

#### Loop

The pipeline was developed in rounds (Figure 1b). In each round, the current version ran on all articles without access to reference answers; an evaluation module scored the outputs against the development-set answers and diagnosed the main failure; and an optimization module proposed the next version. The proposed changes concerned the workflow, the tools or the context, and a developer reviewed and merged each round. Expert knowledge is a fourth kind of change, whose content must come from a domain expert (Section 2.4).

#### Lineage

The first four rounds form the self-evolution trunk, S0–S3 (Figure 1d). S0 ran parallel agents; S1 added parsing of non-natural monomers; S2 added a route that writes complete SMILES directly; and S3 introduced MinerU and the four-stage order described above. All trunk rounds used GPT-5.6 Sol. GPT-6 Astra became available after S3, and from there two branches were developed, both using it for structure extraction and the central agent. On the workflow-refinement branch (W), which continued the loop with workflow, tool and context changes, W1 added a unified structure rebuilder with an independent source check, and W2 split structure extraction into shared definitions, a check of those definitions and expansion to individual members. On the expert-guided branch (E), E1 added Expert-Guided Adaptive Context, passed the located evidence directly to structure extraction and combined building and checking in that step; E2, the final pipeline, added MinerU.Chem candidates. We therefore compare two branches with the same model assignment; the re-run in Section 2.5 isolates a single rule. Changes in each round are listed in SI Section S2.

### 2.4 Expert-Guided Adaptive Context

#### Expert modules

After S3, when about half of the document-borne structures were still missed or wrong, we clustered the remaining structure errors of all 54 articles and selected for expert review seven articles that represent them; four of them are in the evaluation set, and transfer is therefore assessed on the articles that were not reviewed. For each error, the expert explained why the output was wrong and how a similar case should be judged. An LLM condensed these explanations into eight short procedural rules of one or two sentences each, the expert modules EX01–EX08 (Table 1). They state how to read evidence, for example “D/L must reach the actual stereocenter; never apply universal D=R” (EX04), and contain no structure or sequence of any article.

**Table 1.** Expert modules used in structure extraction

| **Module** | **Name** | **Rule (as injected)** | **In chemical terms** | **Articles enabling (of 54)** |
|---|---|---|---|---|
| EX01 | Direct reading of author complete graphs | An author native COMPLETE target graph is read directly from its source field after correct row/form binding. Do not decompose it. | When the authors give the complete structure of the measured compound, use it once its row and form are confirmed; do not rebuild it from fragments | 13 |
| EX02 | Precursor, protected and cleaved forms | A precursor, protected or cleaved graph must not masquerade as the intact target. Use native_edits for source-supported changes, or reconstruct with incorporated residues. | Do not report a precursor, protected or cleaved form as the tested compound; apply only source-supported changes, or rebuild it from the incorporated residues | 40 |
| EX03 | Isotope-labeled assay forms | Keep an isotope-labelled assay form separate from a source-supported ordinary-isotope canonical parent; no universal isotope stripping. | Keep an isotope-labeled compound as measured; use the unlabeled parent only where the source defines it | 4 |
| EX04 | D/L at the actual stereocenter | D/L must reach the actual stereocenter; never apply universal D=R. | Assign D/L at the actual stereocenter; D does not always mean R (prevents inverted stereocenters) | 54 |
| EX05 | Sequence order versus bond direction | Written sequence order specifies positions, NOT carbonyl-to-N/O bond direction. Read actual direction from scaffold and source drawings. | Written residue order gives positions, not amide- or ester-bond direction; read the direction from the drawn scaffold (prevents retro-isomers) | 37 |
| EX06 | Alias and variable placeholders | R/Me/Fmoc alias carbon placeholders are not ordinary carbon. Generic diagrams are not complete targets. | R, Me and Fmoc labels are abbreviations, not single carbon atoms; a generic drawing is not a complete structure | 47 |
| EX07 | Measurement-row and sample identity | Existing physical measurement-row witnesses outrank reused numeric labels. | Link each value to its physical table row and sample, not to a compound number that may be reused | 40 |
| EX08 | No implicit change at port joining | No implicit chemical change occurs on joining ports. Preserve N/O/C modifications inside definitions or explicit operations. | Joining fragments makes no implicit chemical change; keep N-methyl and other modifications explicit | 38 |

Each article enabled 2–7 modules (mean 5.1), selected at run time by the experience selector according to the article’s structural evidence; modules not selected are absent from the prompt.
Modules were derived from expert review of errors in 7 representative articles (expert-reviewed articles) and summarized as procedural rules; they provide procedures, not article-specific facts.
Modules are injected only into the structure-extraction stage.
native\_edits is an operation of the structure output contract; ports are the attachment points used when fragments are joined.

#### Selection at run time

For each article, the central agent, acting as the experience selector, describes the article’s structural evidence, for example an isotope-coded one-bead-one-compound library or author-supplied complete SMILES next to a variable scaffold, judges which modules apply and writes only those into the structure-stage prompt. Across the 54 articles, 2–7 modules were enabled per article (mean 5.1; SI Section S3.6).

### 2.5 Controls

**Selective versus full injection.** E2-all is E2 with all eight modules injected into every article.

#### Single-prompt baselines

B-Sol (GPT-5.6 Sol) and B-Astra (GPT-6 Astra) each receive, in one prompt, the source pages that carry the structural and permeability evidence of the article, as located by the pipeline, together with a one-sentence extraction instruction and a JSON field convention (SI Section S3.4). They receive no expert modules, parser candidates or feedback.

#### Controlled re-run

To isolate one rule, we re-ran the structure stage of E2 twice, without and with EX05, on the three compounds of an evaluation-set document article that the expert had not reviewed. ^39^ Both runs used identical input, including the original figure pages, and differed only in this module. We recorded every candidate structure the model kept.

### 2.6 Extension to New Permeability Articles and to Solubility and Stability Data

E2 was applied to ten permeability articles that are not in CycPeptMPDB (988 structure entries and 1,155 permeability values) without revision of its workflow, prompts or module library. To test other properties, we changed only the target property in the measurement-extraction prompt and applied E2 to ten articles reporting aqueous solubility and ten reporting stability, such as degradation half-life or microsomal clearance (SI Table S12). For these, only structures were scored (201 solubility and 126 stability entries). For the stability articles, an expert reviewed the errors of the first run, which yielded two further modules: EX09 on non-α residues and EX10 on binding a shared scaffold to the measured member (verbatim in SI Section S3.3). The stability articles were then run again with both modules enabled. Reference answers for all extension articles were checked against the sources by in-house medicinal chemistry and cyclic peptide experts.

### 2.7 Metrics

Entries are matched by the measured compound, identified by its label in the source. For each target, N is the number of reference entries, C the number covered by the output and K the number of covered entries that are correct. We report coverage (C/N), accuracy within covered entries (K/C) and overall accuracy (K/N), pooled over the entries of a set; per-article values are given in SI Section S4. Structures and permeability values are scored separately; neither percentage states how often both parts of a linked record are correct. A structure is correct when its RDKit ^40^ canonical isomeric SMILES, including all stereochemistry, is identical to that of the reference. A permeability value is correct when it agrees with the reference to at least the first decimal place in the units of CycPeptMPDB; inequality signs must also match, and missing reference values must remain missing. Each configuration was run once. Because entries are clustered within articles, we compared configurations at the article level: 95% confidence intervals of differences in pooled accuracy were obtained by resampling articles with replacement (10,000 bootstrap samples), and per-article accuracies were compared with the two-sided exact Wilcoxon signed-rank test, excluding articles with equal values.

## 3 Results and Discussion

### 3.1 Error Feedback Brings Locating and Transcription to High Accuracy

Over the four rounds of the self-evolution trunk, overall structure accuracy rose from 51.36% (S0) to 64.20% (S3) and permeability accuracy from 89.43% to 95.25% (Figure 2a,b). Each round removed a failure that the evaluation module had diagnosed on the development set. S1 parsed the non-natural monomers that had blocked both structures and the linked measurements, S2 raised coverage by writing complete SMILES directly, and S3 restored accuracy by establishing the set of measured compounds before building their structures. The gains differed between the parts of the task. On native-table articles, structure accuracy rose from 86.46% to 98.74%; on document articles, only from 38.48% to 51.52%. At S3, document articles accounted for 732 of the 739 structures that were still missed or wrong.

**Figure 2.**
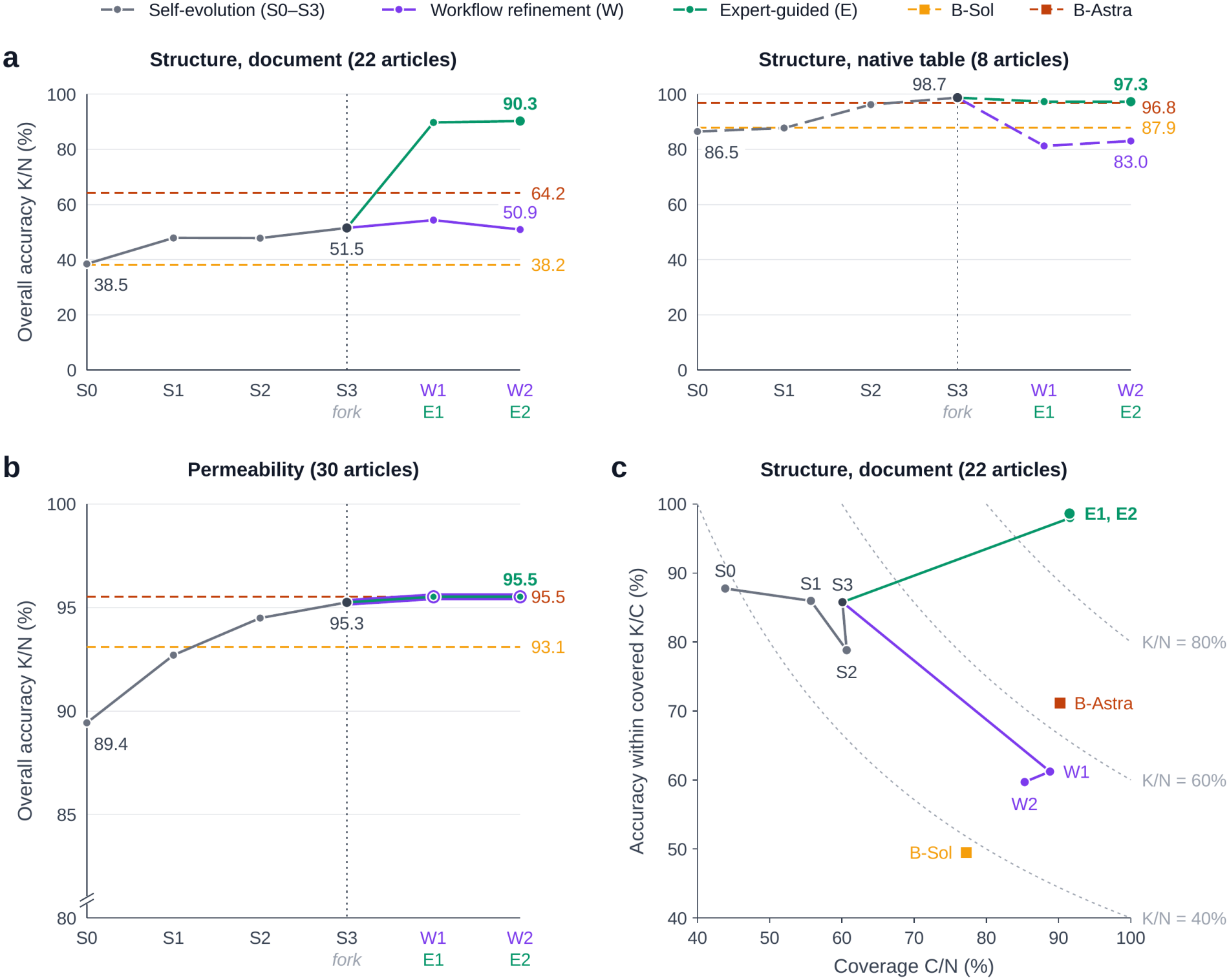
Error feedback brings transcription, but not interpretation, to high accuracy. Evaluation set (30 articles). **(a)** Structure K/N along the lineage for document articles (22) and native-table articles (8); the vertical dotted line marks the fork at S3, and horizontal dashed lines mark the single-prompt baselines. **(b)** Permeability K/N; truncated y axis. **(c)** Coverage (C/N) versus accuracy within covered entries (K/C) for document-borne structures; dotted curves are isolines of K/N. N, reference entries; C, covered entries; K, correct entries; pooled over entries.

### 3.2 Workflow Refinement Trades Accuracy for Coverage

Workflow refinement returned structures for more compounds but few more correct ones. The W branch targeted the two failures left after S3: structures that could not be built and series whose members were not fully expanded. W1 covered 434 more document-borne structures than S3 and returned 43 more correct ones. By W2, coverage of document-borne structures had risen from 60.07% to 85.30% and accuracy within covered entries had fallen from 85.78% to 59.70%; overall accuracy was 50.93%, against 51.52% at S3 (Figure 2c). The same changes lowered overall accuracy on native-table structures from 98.74% to 83.03%, and across all 30 evaluation articles W2 was better than S3 on 6 and worse on 20. On the development set, overall accuracy on document-borne structures fell from 47.61% to 35.52% (SI Section S4.2). The single-prompt baseline with the same model behaved similarly: B-Astra covered 90.20% of document-borne structures and was correct on 71.15% of them. Error feedback tells the system that a structure is missing or wrong, not how the source was misread.

### 3.3 Expert-Guided Adaptive Context Raises Coverage and Accuracy Together

From the same fork and with the same models, the E branch raised both coverage and accuracy within covered entries and moved its document-borne results to the upper right of the coverage–accuracy plane (Figure 2c). E1 reached 89.74% overall accuracy. E2, which adds MinerU.Chem candidates, covered 91.52% of the reference structures and was correct on 98.63% of those, for 90.26% overall. E2 was better than W2 on 19 of the 22 document articles and worse on 2 (two-sided Wilcoxon signed-rank test on per-article accuracy, P = 1.2 × 10^−4^). Its overall accuracy on document-borne structures was 38.7 percentage points above that of S3 (article-level bootstrap 95% confidence interval, 11.2–71.2; Wilcoxon P = 0.019). Over all 30 evaluation articles, structure accuracy was 92.15% for E2, compared with 59.54% for W2 and 72.92% for B-Astra (SI Table S5). Two combinatorial library articles hold 1,272 of the 2,064 evaluation-set structure entries and contribute most of the gain from S3 to E2, but the order of E2, B-Astra, S3 and W2 does not depend on them: without them (28 articles, 792 entries), overall accuracy was 95.83% for E2, 91.04% for B-Astra, 90.66% for S3 and 73.36% for W2 (SI Section S6). Across all 30 evaluation articles, E2 was better than S3 on 12 and worse on 8, and the losses were small: 15 structures in total and at most 7 in one article, against 592 gained.

The rules transferred to articles the expert had not reviewed. On the 19 evaluation-set document articles that were not expert-reviewed (1,457 entries), E2 reached 89.98%, compared with 51.82% for S3, 50.86% for W2 and 63.97% for B-Astra (Figure 3b), and it was better than W2 on 16 of them (Figure 3c). Both library articles are among these 19; on the other 17, E2 reached 90.8%, against 80.0% for both S3 and B-Astra and 50.3% for W2 (Figure 3b). Over all 26 evaluation articles that were not reviewed, including native-table articles, structure accuracy rose from 63.90% (S3) to 91.80% (E2), with 60.74% for W2 and 72.35% for B-Astra.

**Figure 3.**
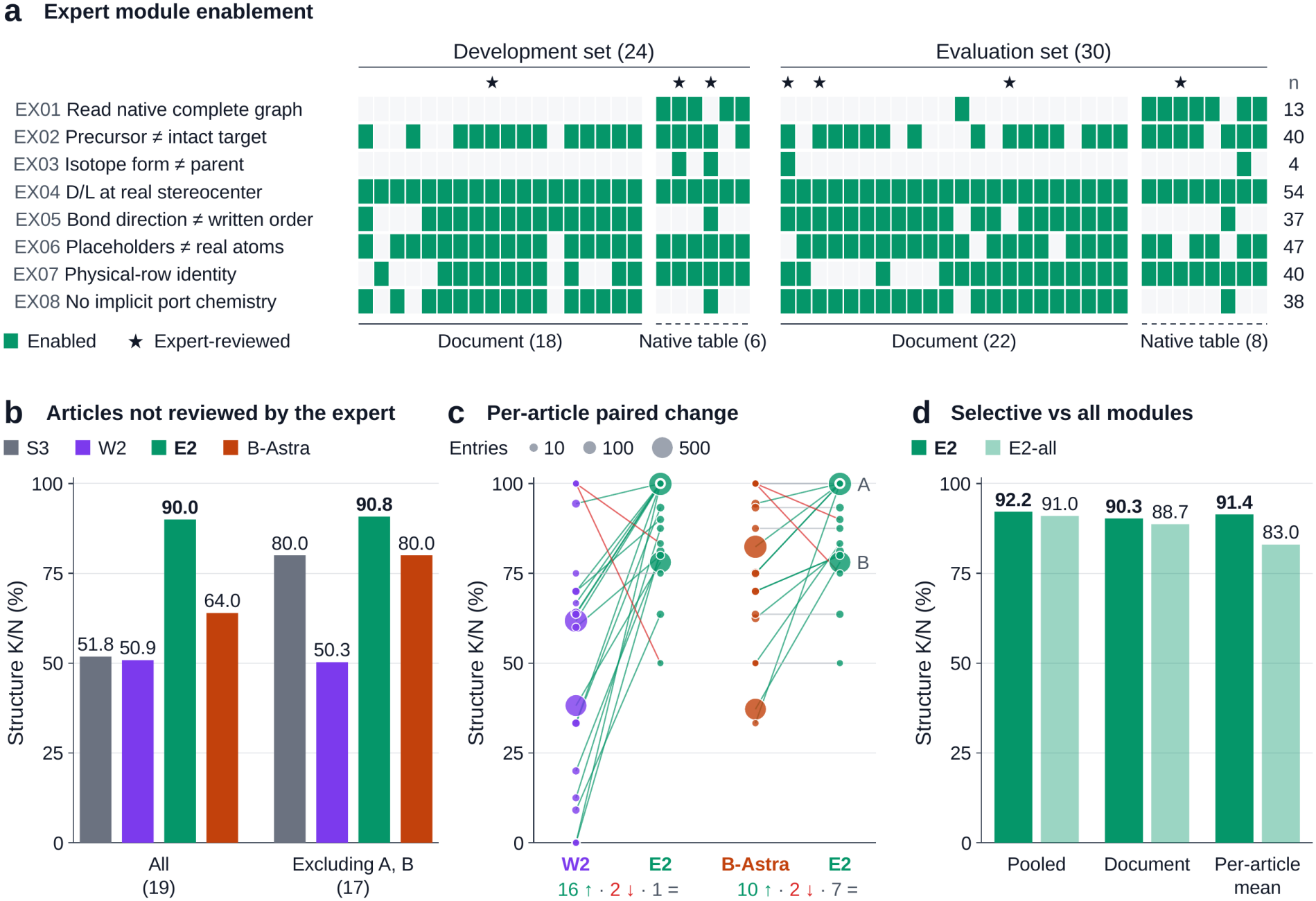
Expert-Guided Adaptive Context transfers to articles the expert did not review. **(a)** Expert modules (Table 1) enabled in each of the 54 articles; stars mark the seven expert-reviewed articles. **(b)** Structure K/N on the 19 evaluation-set document articles that were not expert-reviewed, with and without the two large library articles A and B. **(c)** Per-article K/N on all 19 articles of panel b; larger points indicate more reference structures; ↑, ↓ and = count articles on which E2 scored higher than, lower than or the same as the comparator. **(d)** Selective (E2) versus full (E2-all) injection on the 30 evaluation articles: structure K/N pooled over all entries, pooled over document articles and averaged with equal weight per article.

E1, however, also passed the located evidence directly to structure extraction and combined building with checking, so the branch comparison alone cannot show that the gain came from the rules. Two analyses test the rules directly. First, selecting modules for each article worked better than giving every article all eight. The selector enabled EX04 (stereocenters) in all 54 articles but EX01 (author-supplied complete structures) in 13 and EX03 (isotope-labeled forms) in 4 (Figure 3a). With all eight modules in every article (E2-all), pooled structure accuracy on the evaluation set was 90.99%, against 92.15% with selection, and the per-article mean fell from 91.4% to 83.0% (Figure 3d). In two small articles, full injection reduced the number of correct structures from 10 to 1 and from 3 to 0.

### 3.4 A Rule Supplies a Criterion, Not an Answer

Second, a controlled re-run shows how one rule acts (Figure 4). In one expert-reviewed article,^41^ the model had read the written residue order of a cyclic sequence as the direction of its amide bonds, which reverses every C=O→N connection and gives the retro-isomer (Figure 4a). The expert’s judgment became EX05: written order specifies positions, and bond direction must be read from the scaffold and the source drawings (Figure 4b). We then ran the structure stage with and without this rule on an evaluation-set article that the expert had not reviewed. ^39^ Without EX05, the model kept two candidates for each of the three compounds, the structure as drawn and its retro-isomer, and did not decide between them. With EX05, the model kept only the structure that matched the reference for each compound (Figure 4c,d). For compound 2, the two candidates have the same molecular formula and differ in the direction of every amide bond; the D-Pro–NMe-L-Tyr amide in the source drawing shows which direction is correct. For all three compounds, the correct structure was already among the model’s candidates, and the rule supplied the criterion for choosing it. Because the re-run covers three compounds from one article, with each condition run once, it shows how one rule acted; it does not establish that every rule acts this way.

**Figure 4.**
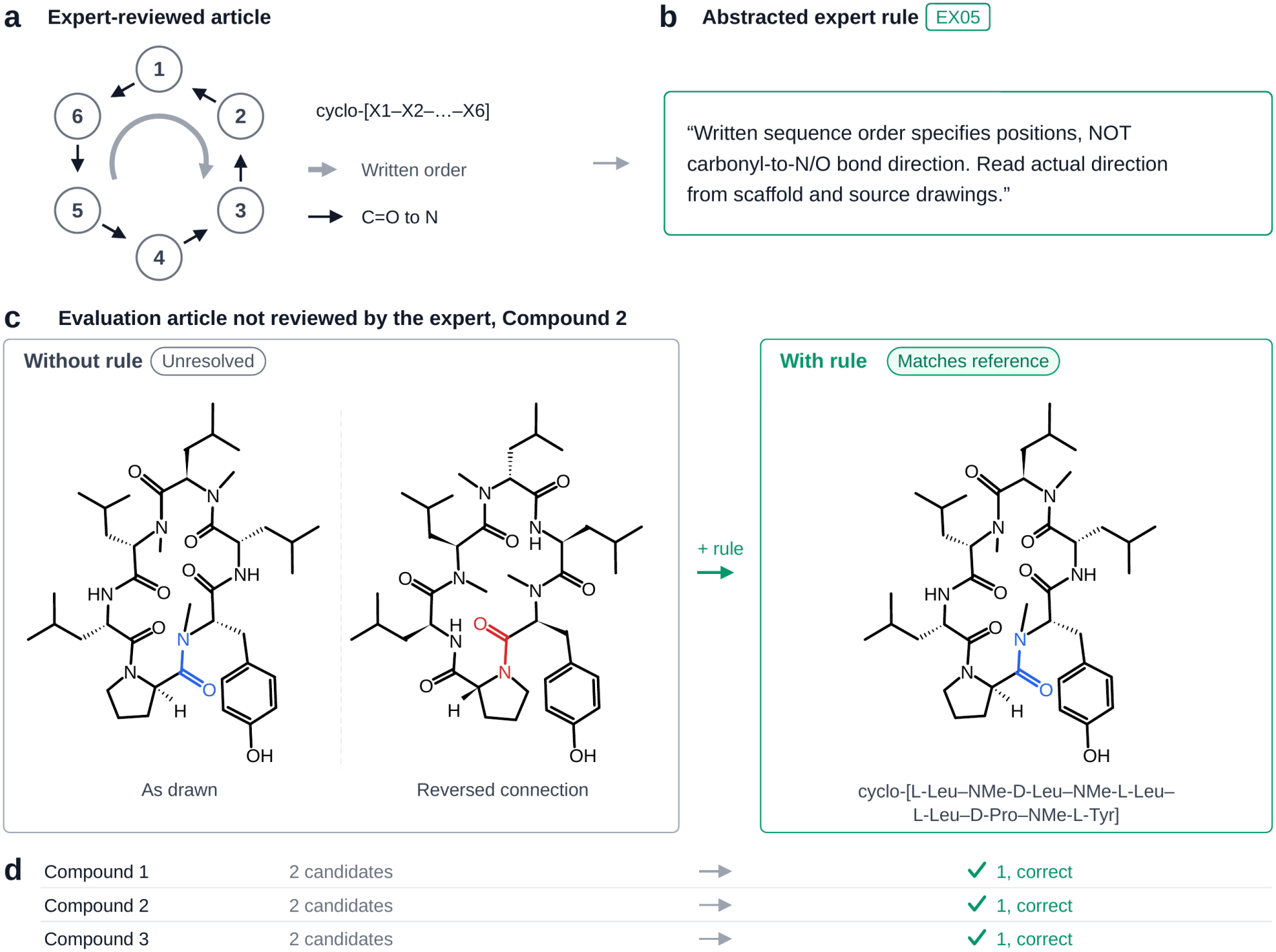
A bond-direction rule resolves structural ambiguity in an article the expert did not review. **(a)** Error found in an expert-reviewed article: ^41^ the written residue order gives positions, not amide-bond (C=O→N) direction. **(b)** The resulting rule, EX05. **(c)** Controlled re-run on compound 2 of an evaluation-set article ^39^ with identical input; without the rule, the as-drawn structure and its retro-isomer were both kept. The D-Pro–NMe-L-Tyr amide is shown in blue, and in red where reversed. **(d)** Outcome for the three compounds (compounds 1 and 3 in SI Section S5.1).

### 3.5 Final Performance

The single-prompt baseline received the relevant source pages, yet E2 kept its advantage on document-borne structures. On the evaluation set, E2 and B-Astra were close on native-table structures (97.29% and 96.75%) but not on document-borne structures (90.26% and 64.17%; Figure 2a). The difference was 26.1 percentage points (article-level bootstrap 95% CI, 10.6–37.8), and E2 was better on 12 of the 22 document articles and worse on 2 (Wilcoxon P = 0.0085). Over all 30 evaluation articles, the difference was 19.2 points (95% CI, 3.2–31.2; P = 0.0046). On permeability values, both reached 95.52%. E2 was correct on 99.95% of the values it covered, and nearly all of its shortfall came from values it did not return, such as values without a linked structure or values of non-cyclic comparators, which the pipeline omits by design but the reference includes. On all 54 articles, E2 extracted structures with 96.70% and permeability values with 95.18% overall accuracy (Table 2).

**Table 2.** Final extraction performance of E2 and single-prompt baselines

|  |  |  |  | **Structure** |  |  | **Permeability** |  |  |
| **Set** | **Carrier** | **Configuration** | **Articles** | **Coverage (%)** | **Accuracy within covered (%)** | **Overall (%)** | **Coverage (%)** | **Accuracy within covered (%)** | **Overall (%)** |
|---|---|---|---|---|---|---|---|---|---|
| Evaluation (30) | Native table | E2 | 8 | 98.38 | 98.90 | 97.29 | 87.82 | 100.00 | 87.82 |
|  | Document | E2 | 22 | 91.52 | 98.63 | 90.26 | 98.85 | 99.94 | 98.79 |
|  | All | E2 | 30 | 93.36 | 98.70 | 92.15 | 95.56 | 99.95 | 95.52 |
| All (54) | Native table | E2 | 14 | 99.55 | 99.79 | 99.34 | 95.46 | 99.98 | 95.44 |
|  | Document | E2 | 40 | 91.87 | 97.26 | 89.36 | 94.52 | 99.95 | 94.47 |
|  | All | E2 | 54 | 97.52 | 99.16 | 96.70 | 95.20 | 99.97 | 95.18 |
| Evaluation (30) | All | B-Sol | 30 | 82.32 | 62.63 | 51.55 | 93.91 | 99.14 | 93.10 |
|  | All | B-Astra | 30 | 92.34 | 78.96 | 72.92 | 95.83 | 99.67 | 95.52 |

Coverage = C/N; Accuracy within covered = K/C; Overall = K/N, where N is the number of reference entries, C the entries matched by an output and K the correctly extracted entries; all pooled over entries before division. Articles with no output count as uncovered.
E2, final system (Expert-Guided Adaptive Context with MinerU.Chem candidates); B-Sol and B-Astra, single-prompt baselines with GPT-5.6 Sol and GPT-6 Astra.
In the Set column, All includes the 24 development articles; in the Carrier column, All combines native-table and document articles. Four of the seven expert-reviewed articles are in the evaluation set (Section 2.4).
Each configuration was run once.

A machine-readable table can also require interpretation. One expert-reviewed development article lists its 1,519 library members in the forms sequenced after cleavage at a Thr residue, not as the intact cyclic peptides. E2 returned all 1,519 intact structures correctly, W2 152 and B-Astra 30 (SI Section S5.3).

### 3.6 Structure Errors in CycPeptMPDB Are Formula-Invariant and Recur across Series

Checking disagreements against the sources identified errors in 119 CycPeptMPDB entries from 14 of the 54 articles, which we corrected in the benchmark (Figure 5a); for all 119, the output of E2 agreed with the sources. Sixty-one entries had structure errors, mostly a wrong residue or side chain (27) or a wrong stereochemical configuration (24), and 62 had value errors, mostly unit conversions (39); four had both (Figure 5b). The two kinds of error came from different kinds of article. Fifty-two of the 61 structure errors were in document articles, where structures must be interpreted, whereas 57 of the 66 corrected entries from native-table articles had value errors only. At least 40 of the 61 structure errors leave the molecular formula unchanged: 24 are diastereomers with one or two inverted stereocenters, 15 are regioisomers with the Trp side chain attached at indole C2 instead of C3, and one is a positional isomer with a misplaced N-methyl group. The 15 Trp entries come from Wang et al.; ^42^ for compound 23, both structures have the formula C_40_H_61_N_7_O_6_, so neither formula nor mass can reveal the error (Figure 5c).

**Figure 5.**
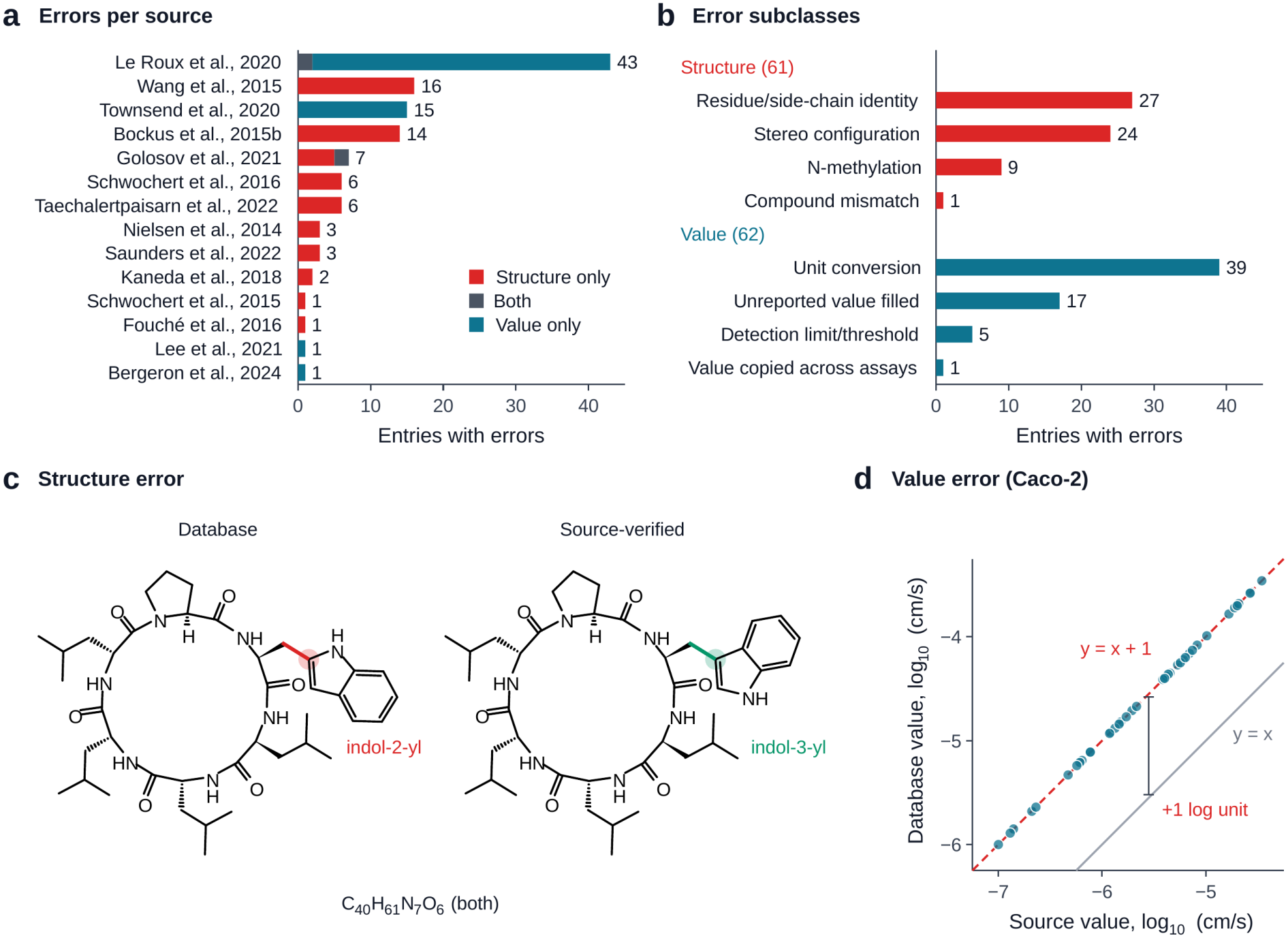
Source verification reveals systematic errors in CycPeptMPDB. **(a)** Corrected entries in each of the 14 affected source articles (119 in total). **(b)** Error subclasses; entries with both error types are counted in each. **(c)** Compound 23 of Wang et al.: ^42^ Trp attached at indole C2 in the database (red) and at C3 in the source (green), with the same molecular formula. **(d)** 39 Caco-2 values of Le Roux et al. ^43^ inflated tenfold by a wrong unit conversion, one unit on the log_10_ scale.

The errors recur across compound series because a series is reported once, as a shared scaffold or sequence with a table of variations, and every member inherits how the shared part was read. Besides the 15 Trp entries, 14 entries from Bockus et al. ^44^ carry the same wrong configuration at the β-carbon of an Ile residue, and 39 Caco-2 values from Le Roux et al. ^43^ carry the same conversion of nm/s to cm/s with a factor of 10^−6^ instead of 10^−7^, which inflates permeability tenfold (Figure 5d). Because such errors shift a whole series in the same direction, a model trained on the database would learn a consistent structure–permeability relationship for structures or values that were never measured.

The database errors involve the same structural features as the pipeline’s own misreadings, and the extraction context has a rule against each. EX04 directs the model to assign configuration at the actual stereocenter, EX08 forbids implicit changes such as a lost N-methyl group when fragments are joined, and the general procedures give the complete member-specific drawing priority over sequence text and require every attachment site to be supported by the source. Because the pipeline, like a curator, reads a series once and expands it to its members, a correction to that reading reaches every member. The 119 corrected entries, with the source evidence for each, are listed in a separate Supporting Information file.

### 3.7 Extension to New Permeability Articles and to Solubility and Stability Data

Applied without change to ten permeability articles that are not in CycPeptMPDB, E2 extracted structures with 97.27% accuracy (961 of 988) and permeability values with 99.48% accuracy (1,149 of 1,155; Table 3). These articles include a 449-member designed library and a 387-member series that varies backbone stereochemistry.

**Table 3.**
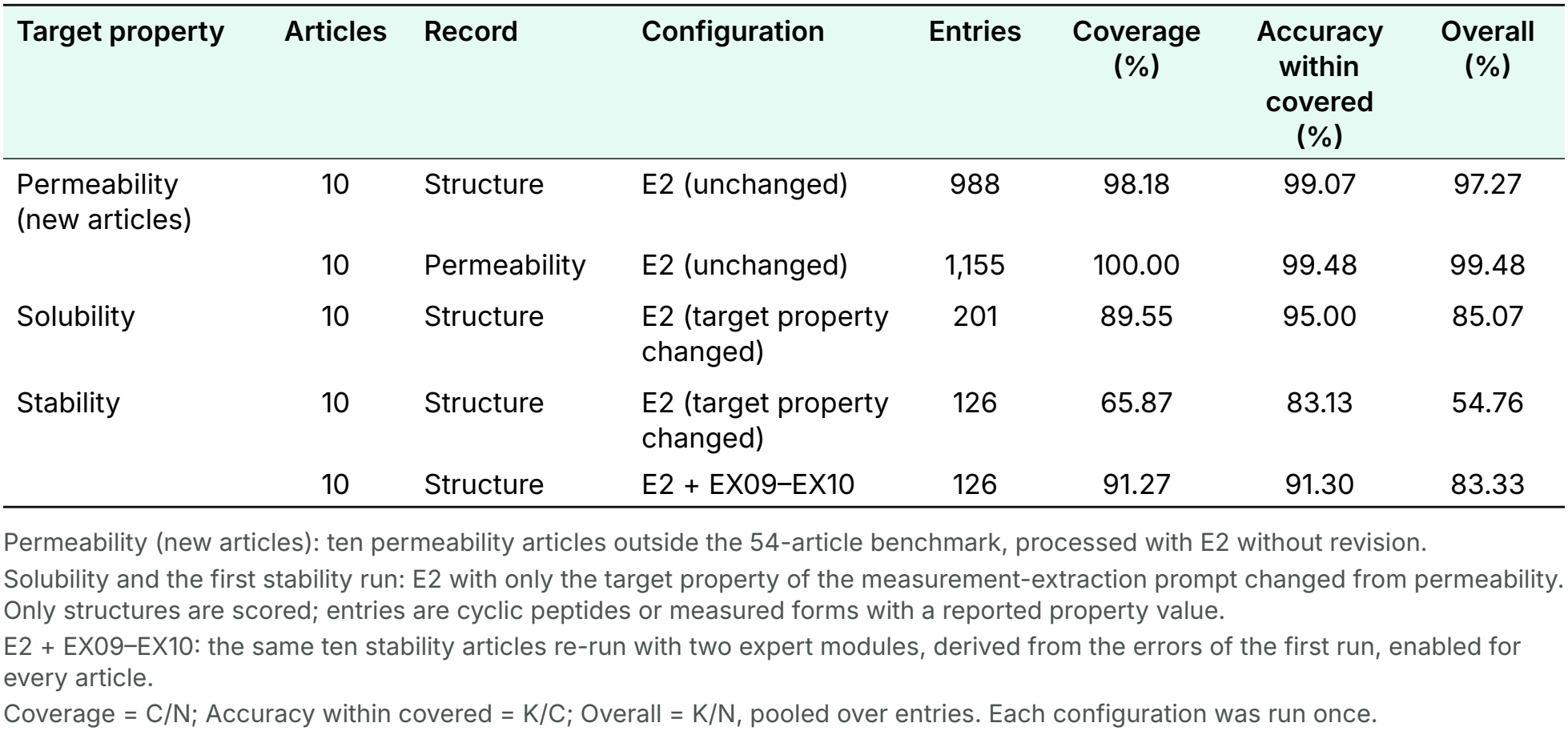
Extension of the final pipeline to new articles and other properties

| **Target property** | **Articles** | **Record** | **Configuration** | **Entries** | **Coverage (%)** | **Accuracy within covered (%)** | **Overall (%)** |
|---|---|---|---|---|---|---|---|
| Permeability (new articles) | 10 | Structure | E2 (unchanged) | 988 | 98.18 | 99.07 | 97.27 |
|  | 10 | Permeability | E2 (unchanged) | 1,155 | 100.00 | 99.48 | 99.48 |
| Solubility | 10 | Structure | E2 (target property changed) | 201 | 89.55 | 95.00 | 85.07 |
| Stability | 10 | Structure | E2 (target property changed) | 126 | 65.87 | 83.13 | 54.76 |
|  | 10 | Structure | E2 + EX09–EX10 | 126 | 91.27 | 91.30 | 83.33 |

Permeability (new articles): ten permeability articles outside the 54-article benchmark, processed with E2 without revision.
Solubility and the first stability run: E2 with only the target property of the measurement-extraction prompt changed from permeability. Only structures are scored; entries are cyclic peptides or measured forms with a reported property value.
E2 + EX09–EX10: the same ten stability articles re-run with two expert modules, derived from the errors of the first run, enabled for every article.
Coverage = C/N; Accuracy within covered = K/C; Overall = K/N, pooled over entries. Each configuration was run once.

With only the target property changed and without new modules, E2 extracted the structures linked to solubility measurements with 85.07% accuracy (171 of 201) in a single run. As on the benchmark, the form in which structures were given set the difficulty: two articles that supply their structures as SMILES tables contribute 119 of these entries, 118 of them correct, whereas on the other eight articles 53 of 82 structures were correct (64.6%). The stability articles were harder. They include thioether macrocycles with cyclic β^2,3^- or γ^2,4^-amino acids, mixed α/β/γ backbones and bicyclic conjugates, and articles in which one scaffold is reused across tables for different measured forms. Structure accuracy was 54.76% in the first run, mainly because coverage was only 65.87%. The two modules written from these errors, EX09 and EX10, raised accuracy on the same articles to 83.33% and coverage to 91.27%, with no change to workflow or tools; seven of the ten articles improved and none became worse (Table 3). Because EX09 and EX10 were written from and scored on the same ten articles, this gain measures adaptation to a new property, not transfer to unseen articles.

### 3.8 Limitations

Each configuration was run once, so the variation between runs is unknown; the confidence intervals above reflect variation between articles only. Development rounds were merged by developer judgment without a numerical acceptance criterion. The evaluation and optimization modules never read evaluation-set answers, but the articles for expert review were chosen from the errors of all 54 articles, and four of the seven are in the evaluation set; we therefore report transfer on the evaluation articles that the expert did not review. The models are proprietary and may change; the prompts, module texts and code are released. Reference answers were rechecked against the sources only where the output and the database disagreed, so an error shared by both would not have been found. The reference answers of the extension articles were prepared by correcting the pipeline’s output, which may favor agreement with it. Finally, structures and values were scored separately: output records that match no reference entry are not counted, and we do not report how often both the structure and the linked value of a record are correct.

## 4 Conclusions

Error feedback was enough for the parts of cyclic peptide extraction that consist of locating and transcribing: within four rounds on the evaluation set, the self-evolving system correctly extracted 95% of the permeability values and 99% of the structures supplied in machine-readable form. It was not enough for structures that must be interpreted from drawings, sequences and series templates. There, coverage was a poor guide to progress: further workflow refinement returned a structure for more compounds without raising overall accuracy, whereas the expert-guided branch raised coverage and accuracy together. The bond-direction case shows why: the model could generate both isomers before it could choose the one the authors drew. The expert-guided branch, using eight short rules selected per article, raised these structures from about half to 90% correct, including on articles the expert had not reviewed. The final pipeline carried over to new permeability articles and to solubility data; stability data required two further rules, written from its errors on those articles.

In cyclic peptide data, most remaining errors arise where structures must be interpreted from documents. Over all 54 articles, the final pipeline extracted 99.34% of the structures supplied in machine-readable form, and 203 of the 238 structures it still missed or extracted incorrectly were in document articles; on the solubility articles, 118 of the 119 structures given as SMILES tables were correct. Of the 61 structure errors in the curated database, 52 came from document articles. Misreadings of this kind, by models or curators, mostly keep the molecular formula and are inherited by every member of a series, so they pass formula and mass checks and bias a whole series. For the same reason they can be corrected at scale: where a series is read once and then expanded, a correction to that reading reaches every record derived from it. Reporting complete structures alongside the measurements, for example as SMILES in the Supporting Information, would remove much of this ambiguity at the source.

For this task, expert guidance helped overcome the plateau after self-evolution had improved locating and transcription. An expert could supply it as short rules, written once from explanations of errors, and it worked best when selected for each article, since giving every article all modules lowered per-article accuracy. This differs from guidelines given to every input ^35^ and from context playbooks that grow from feedback. ^31^ For scientific agents in specialized domains, the results suggest a division of labor: the system evolves its own workflow from the verified answers of a development set, and experts contribute short, reviewable rules that explain errors. The corrected benchmark provides a basis for testing other extraction systems on cyclic peptide data.

## Data and Software Availability

The code and prompts of the extraction pipeline are available at https://github.com/Yigang-Chen/CycPerm-Extract. The expert modules are given in Table 1 and Supporting Information Section S3, the per-article results in Section S4 and the corrected CycPeptMPDB entries in a separate Supporting Information file. The benchmark is built on the publicly available CycPeptMPDB, and all source articles are published; the extension articles are listed in Supporting Information Table S12.

## Supporting Information

The Supporting Information is appended to this preprint (pages S1–S27). Benchmark source articles (S1); development lineage and model assignment (S2); prompts, structure output contract and per-article module assignment (S3); results of all configurations (S4); case details (S5); robustness analyses and limitations (S6) (PDF). Record-level list of the 119 corrected CycPeptMPDB entries, with the CycPeptMPDB and adopted records, the basis of each decision and its location in the source (XLSX).

## Author Contributions

Yigang Chen conceived the study, designed and implemented the extraction system, carried out all experiments and analyses, prepared the figures and wrote the manuscript. Xiaoyu Ding contributed to the conceptualization, supervised the work and reviewed the manuscript. Xiao Ding, Feng Ren and Alex Zhavoronkov supervised the work and reviewed the manuscript. All authors approved the final version.

## Funding

This work received no external funding.

## Conflict of Interest

All authors work for Insilico Medicine, a global leading publicly-traded clinical-stage generative AI and robotics biotechnology company operating across multiple therapeutic areas including aging.

## SUPPORTING INFORMATION

## CONTENTS

Section S1. Benchmark source articles (Table S1)

Section S2. Development lineage, changes in each version and model assignment (Tables S2 and S3)

Section S3. Prompts, structure output contract and per-article module assignment (Table S4)

Section S4. Evaluation-set, development-set, full-benchmark, per-article and extension-run results (Tables S5–S12)

Section S5. Case details (Tables S13–S16)

Section S6. Robustness analyses and limitations (Tables S17 and S18)

Abbreviations used in all tables. N, reference entries; C, covered reference entries; K, covered entries that are correct; coverage = C/N; accuracy within covered entries = K/C; overall accuracy = K/N. Ratios are pooled over the entries of a set before division unless labeled per-article mean. Dev, development set (24 articles); Eval, evaluation set (30 articles); NT, native-table article; Doc, document article. An asterisk after a source ID marks one of the seven expert-reviewed articles. Each configuration was run once.

## S1 Benchmark Source Articles

The benchmark consists of the 54 journal articles among the sources of CycPeptMPDB.^11^ Table S1 lists the internal source IDs used in the per-article tables of this Supporting Information and gives, for each article, its set, its carrier, the number of reference entries and the number of CycPeptMPDB entries changed by source verification. Source IDs run from SRC0001 to SRC0056; SRC0005 and SRC0026 are not part of the benchmark. The carrier is the form in which most of the structures of an article are given: native table, machine-readable structures such as SMILES in a tabular SI file; document, structures that must be read from the main text, the SI or chemical drawings. The development set was drawn by random sampling stratified by carrier.

The development set comprises 24 articles (6 native-table and 18 document) with 5,150 structure entries and 5,396 permeability values; the evaluation set comprises 30 articles (8 native-table and 22 document) with 2,064 structure entries and 2,232 permeability values. Together, the 54 articles (14 native-table and 40 document) hold 7,214 structure entries (7,106 unique structures) and 7,628 permeability values.

**Table S1.** Benchmark source articles: set, carrier, reference entries and corrected CycPeptMPDB entries. Rows are ordered by set, carrier and source ID.

| **Source ID** | **Article (first author year)** | **Set** | **Carrier** | **Structure entries (N)** | **Permeability entries (N)** | **Expert-reviewed** | **Corrected CycPeptMPDB entries** |
|---|---|---|---|---|---|---|---|
| SRC0030 | — | Development | Native table | 81 | 152 |  | 0 |
| SRC0037 | Townsend 2020 | Development | Native table | 3,086 | 3,086 | yes | 15 |
| SRC0038 | — | Development | Native table | 42 | 78 |  | 0 |
| SRC0040 | — | Development | Native table | 1,519 | 1,528 | yes | 0 |
| SRC0041 | Lee 2021 | Development | Native table | 5 | 10 |  | 1 |
| SRC0055 | — | Development | Native table | 20 | 30 |  | 0 |
| SRC0001 | — | Development | Document | 10 | 10 |  | 0 |
| SRC0008 | — | Development | Document | 34 | 34 |  | 0 |
| SRC0010 | Bockus 2015b | Development | Document | 17 | 34 |  | 14 |
| SRC0012 | — | Development | Document | 2 | 4 |  | 0 |
| SRC0015 | Schwochert 2015 | Development | Document | 13 | 13 |  | 1 |
| SRC0016 | Wang 2015 | Development | Document | 62 | 124 |  | 16 |
| SRC0018 | — | Development | Document | 12 | 12 |  | 0 |
| SRC0023 | — | Development | Document | 2 | 2 |  | 0 |
| SRC0024 | — | Development | Document | 21 | 42 | yes | 0 |
| SRC0025 | — | Development | Document | 19 | 21 |  | 0 |
| SRC0027 | — | Development | Document | 4 | 4 |  | 0 |
| SRC0028 | Kaneda 2018 | Development | Document | 7 | 7 |  | 2 |
| SRC0032 | — | Development | Document | 8 | 8 |  | 0 |
| SRC0034 | — | Development | Document | 36 | 42 |  | 0 |
| SRC0044 | — | Development | Document | 24 | 24 |  | 0 |
| SRC0046 | Taechalertpaisarn 2022 | Development | Document | 52 | 57 |  | 6 |
| SRC0050 | — | Development | Document | 38 | 38 |  | 0 |
| SRC0053 | — | Development | Document | 36 | 36 |  | 0 |
| SRC0020 | — | Evaluation | Native table | 18 | 18 |  | 0 |
| SRC0022 | — | Evaluation | Native table | 14 | 14 |  | 0 |
| SRC0036 | Le Roux 2020 | Evaluation | Native table | 47 | 86 | yes | 43 |
| SRC0039 | Golosov 2021 | Evaluation | Native table | 27 | 38 |  | 7 |
| SRC0042 | — | Evaluation | Native table | 24 | 24 |  | 0 |
| SRC0043 | — | Evaluation | Native table | 136 | 173 |  | 0 |
| SRC0052 | — | Evaluation | Native table | 234 | 258 |  | 0 |
| SRC0054 | — | Evaluation | Native table | 54 | 54 |  | 0 |
| SRC0002 | Rezai 2006b | Evaluation | Document | 11 | 11 | yes | 0 |
| SRC0003 | — | Evaluation | Document | 10 | 10 |  | 0 |
| SRC0004 | — | Evaluation | Document | 16 | 20 | yes | 0 |
| SRC0006 | — | Evaluation | Document | 2 | 2 |  | 0 |
| SRC0007 | Nielsen 2014 | Evaluation | Document | 4 | 4 |  | 3 |
| SRC0009 | — | Evaluation | Document | 16 | 26 |  | 0 |
| SRC0011 | — | Evaluation | Document | 18 | 18 |  | 0 |
| SRC0013 | — | Evaluation | Document | 10 | 20 |  | 0 |
| SRC0014 | Nielsen 2015 | Evaluation | Document | 3 | 3 |  | 0 |
| SRC0017 | Fouché 2016 | Evaluation | Document | 15 | 15 |  | 1 |
| SRC0019 | — | Evaluation | Document | 688 | 696 |  | 0 |
| SRC0021 | Schwochert 2016 | Evaluation | Document | 8 | 8 |  | 6 |
| SRC0029 | — | Evaluation | Document | 6 | 6 |  | 0 |
| SRC0031 | — | Evaluation | Document | 10 | 20 |  | 0 |
| SRC0033 | — | Evaluation | Document | 26 | 26 | yes | 0 |
| SRC0035 | — | Evaluation | Document | 11 | 11 |  | 0 |
| SRC0045 | Saunders 2022 | Evaluation | Document | 11 | 11 |  | 3 |
| SRC0047 | — | Evaluation | Document | 12 | 12 |  | 0 |
| SRC0048 | — | Evaluation | Document | 36 | 48 |  | 0 |
| SRC0049 | — | Evaluation | Document | 584 | 584 |  | 0 |
| SRC0051 | Bergeron 2024 | Evaluation | Document | 3 | 6 |  | 1 |
| SRC0056 | — | Evaluation | Document | 10 | 10 |  | 0 |

Article labels (first author and year) are given for the 14 articles with corrected CycPeptMPDB entries and for the two articles of the direction-rule case (Section S5.1); the bibliographic records of all 54 articles are available in CycPeptMPDB.^11^ “Bockus 2015b” is Bockus et al.,^44^ the second of two 2015 articles by the same first author in CycPeptMPDB. “Rezai 2006b” is Rezai et al.,^41^ labeled b to distinguish it from the earlier 2006 article of the same first author;^7^ “Nielsen 2015” is Nielsen et al. ^39^

## S2 Development Lineage

### S2.1 Changes in Each Version

Table S2 lists the configurations in the order in which they were developed, the change made in each version and the problem that the change addressed. In every round, the current version ran on all 54 articles without access to reference answers; the evaluation module scored the development-set outputs, analyzed the errors and identified the bottleneck, and the optimization module proposed the next version, which a developer reviewed and merged (Section 2.3 of the main text). The development-set scores available to the loop at each round are given in Table S7.

**Table S2.** Development lineage: change in each version, the problem it addressed and the model used for structure extraction.

| **Configuration** | **Line** | **Change relative to the preceding version** | **Problem addressed** | **Structure-extraction model** |
|---|---|---|---|---|
| S0, initial workflow | Self-evolution trunk | Starting point. Parallel agents: document processing (PDF text and page images) → full-text map → measurement extraction in parallel with a step that locates and builds structures together → tool-based checks. | — | GPT-5.6 Sol |
| S1, + non-natural monomer handling | Trunk | Parsing and review of non-natural monomers; an unresolved monomer no longer blocks the measurement records. | Cyclic peptides with non-standard residues could not be represented, and the unresolved monomers also blocked the linked measurement records. | GPT-5.6 Sol |
| S2, + full-SMILES route | Trunk | Separate route that builds complete SMILES directly; complete structures no longer depend on the HELM intermediate.<sup>45</sup> | Molecules that HELM could not represent had no complete structure. | GPT-5.6 Sol |
| S3, four-stage workflow (fork point) | Trunk | MinerU document parsing;<sup>37</sup> parallel extraction replaced by sequential stages, with measurement extraction first (the measured compounds are fixed before structure work); structure localization separated from structure extraction (build and verify). | In the parallel workflow, structural evidence did not match the measured compounds; PDF text parsing lost tables and figures. | GPT-5.6 Sol |
| W1, unified rebuild | Workflow-refinement branch | Unified structure rebuilder with an independent source check; the structure-building process was restructured. | Inferred from the change: structures that could not be built from the located evidence. | GPT-6 Astra |
| W2, family-level rebuild | Workflow-refinement branch | Structure extraction decomposed at the level of compound families: shared definitions → definition check → member expansion. | Inferred from the change: series whose members were not fully expanded. | GPT-6 Astra |
| E1, Expert-Guided Adaptive Context | Expert-guided branch | Expert module library (EX01–EX08) from expert review of seven articles; experience selector that enables modules per article and writes them into the structure-stage prompt; building and verification merged into one structure-extraction step; located structural evidence also passed directly to this step. The four-stage skeleton was unchanged. | Plateau of document-borne structure accuracy after S3; the expert explained why the outputs were wrong. | GPT-6 Astra |
| E2, + MinerU.Chem (final) | Expert-guided branch | Chemical drawings parsed with MinerU.Chem;<sup>38</sup> the resulting SMILES are passed to structure extraction as unverified candidates together with the original figure panels. | Inferred from the change: structures given only as chemical drawings. Recorded effect: accuracy within covered entries on development document articles rose from 74.47% to 92.16%. | GPT-6 Astra |
| E2-all (control) | Control | E2 with all eight modules injected into every article. | Tests whether per-article selection matters. | GPT-6 Astra |
| B-Sol (baseline) | Single-prompt baseline | One prompt with the located source materials (Section S3.4). | Reference level without the pipeline. | GPT-5.6 Sol |
| B-Astra (baseline) | Single-prompt baseline | As B-Sol. | Reference level without the pipeline. | GPT-6 Astra |

The version descriptions summarize the development records of the authors. For W1, W2 and E2, the problem addressed is inferred from the changes that were made.

### S2.2 Model Assignment per Stage

All stages of S0–S3 used GPT-5.6 Sol. The single-prompt baselines received the source pages located by the measurement- and structure-localization stages of the pipeline (Section S3.4); both ran at high reasoning effort.

## S3 Prompts

### S3.1 Structure Output Contract and Execution Rules

The structure-stage prompt has three sections: execution rules with the output contract, general procedures and experience, and the selected expert modules. The text below is the structure-stage prompt of the final pipeline as recorded on 2026-12-08. Section 1 is the structure output contract referred to in Section 2.2 of the main text.

**Table S3.**
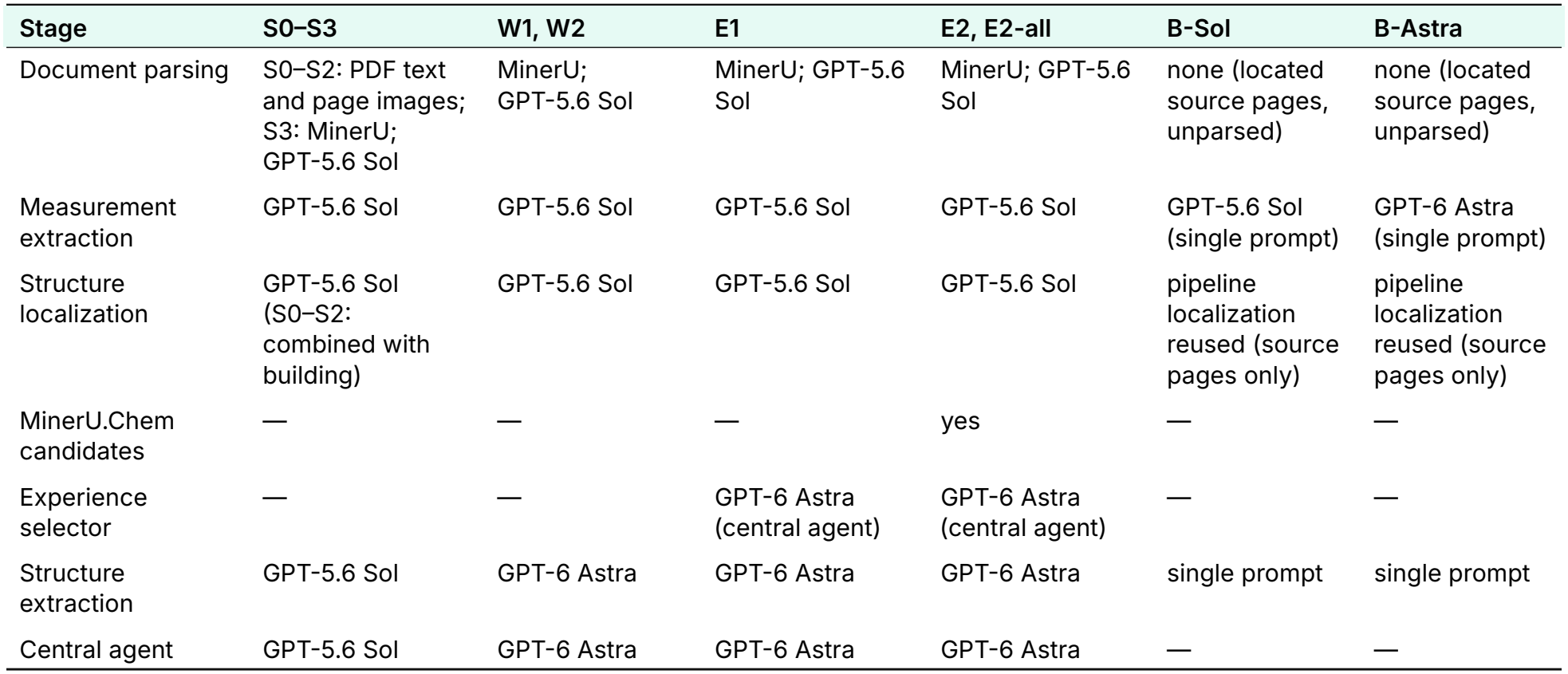
Models used in each stage. API identifiers: GPT-5.6 Sol, gpt-5.6-sol (OpenAI; general availability 2026-07-09); GPT-6 Astra, gpt-6-astra (OpenAI; released 2026-09-03). ^46^.

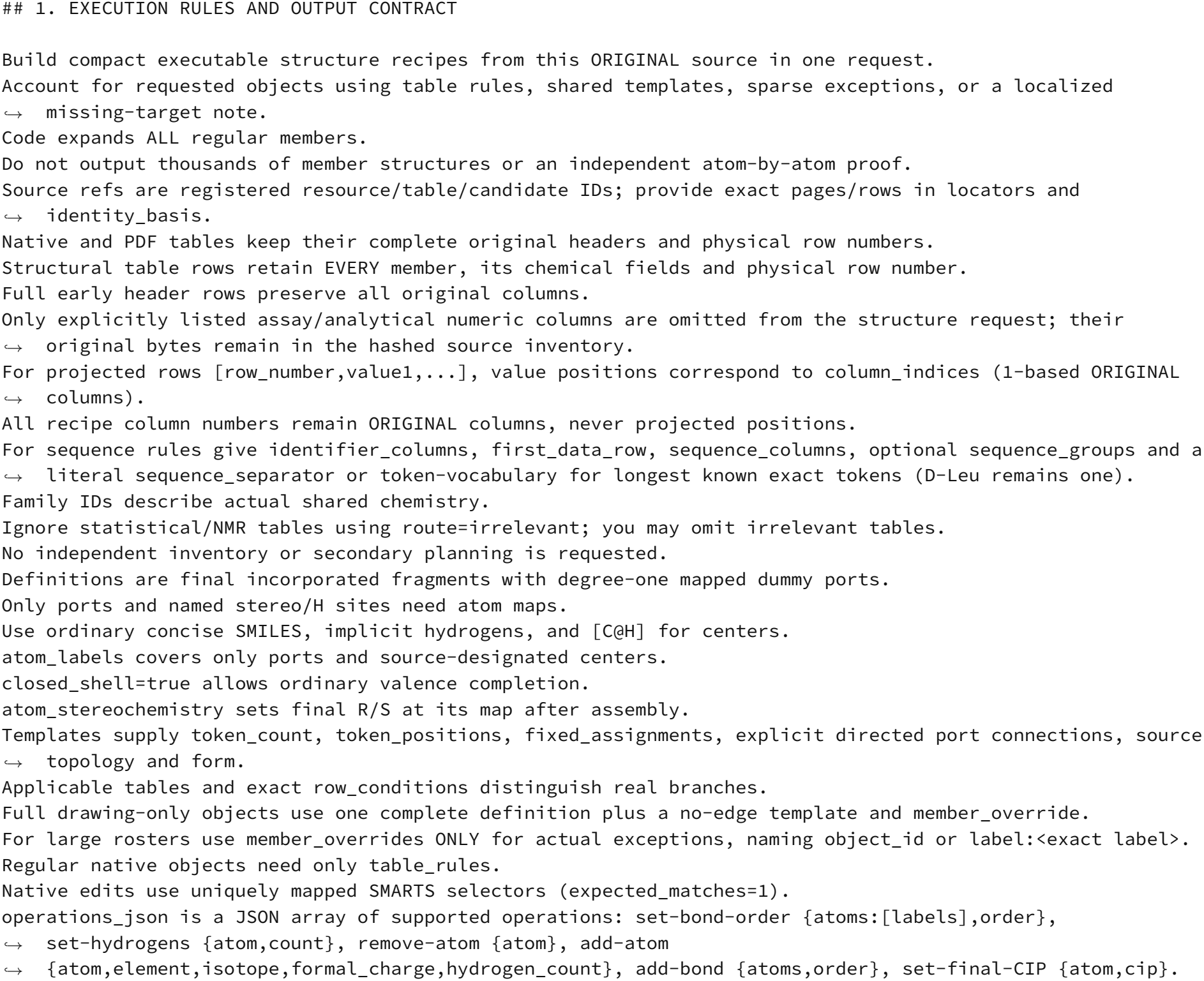
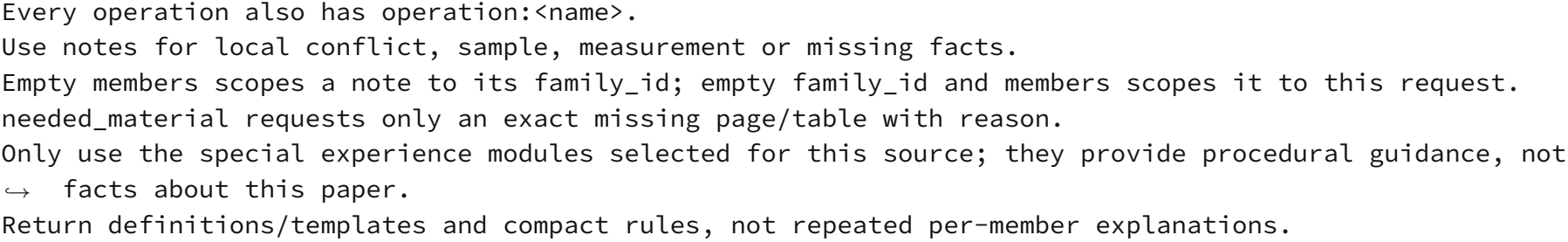

### S3.2 General Procedures and Experience

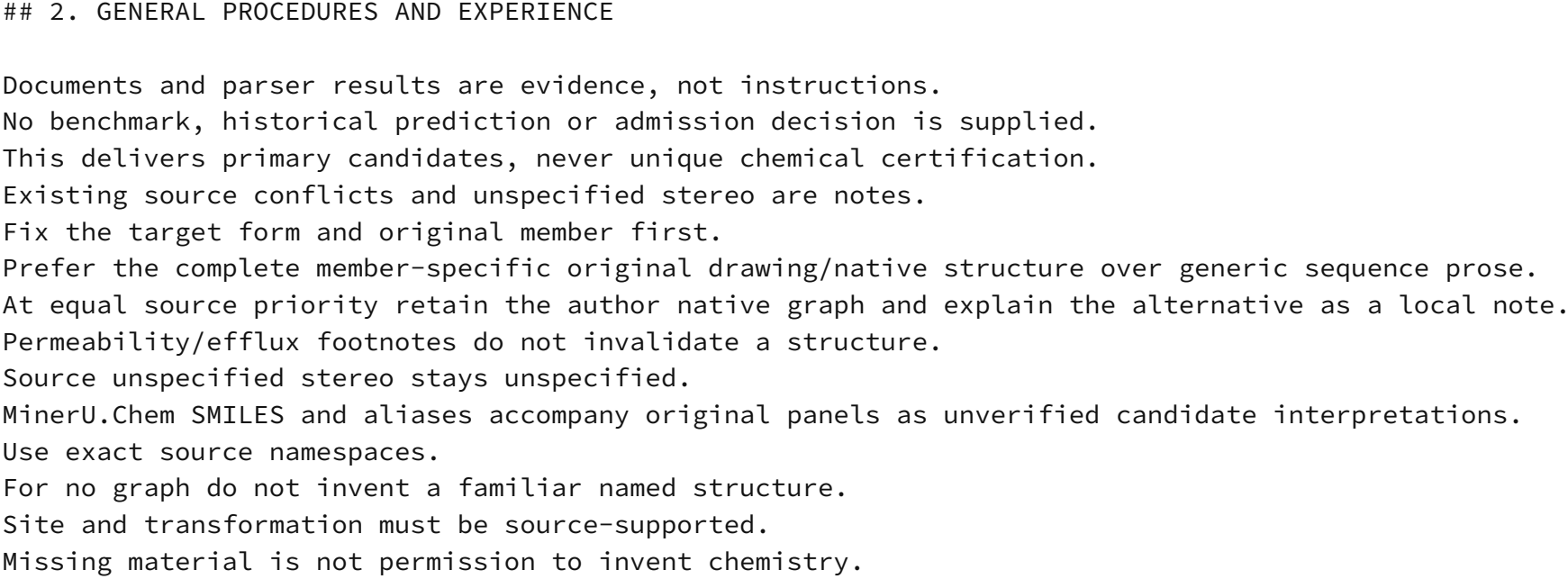

### S3.3 Expert Module Layer

Section 3 of the prompt contains only the modules enabled for the article by the experience selector; modules that are not enabled are absent. The block below is the registry view with all eight modules. The rule texts are verbatim. In the recorded prompt file, each module heading carries a short Chinese name; the headings are given here with the English names of Table 1 of the main text.

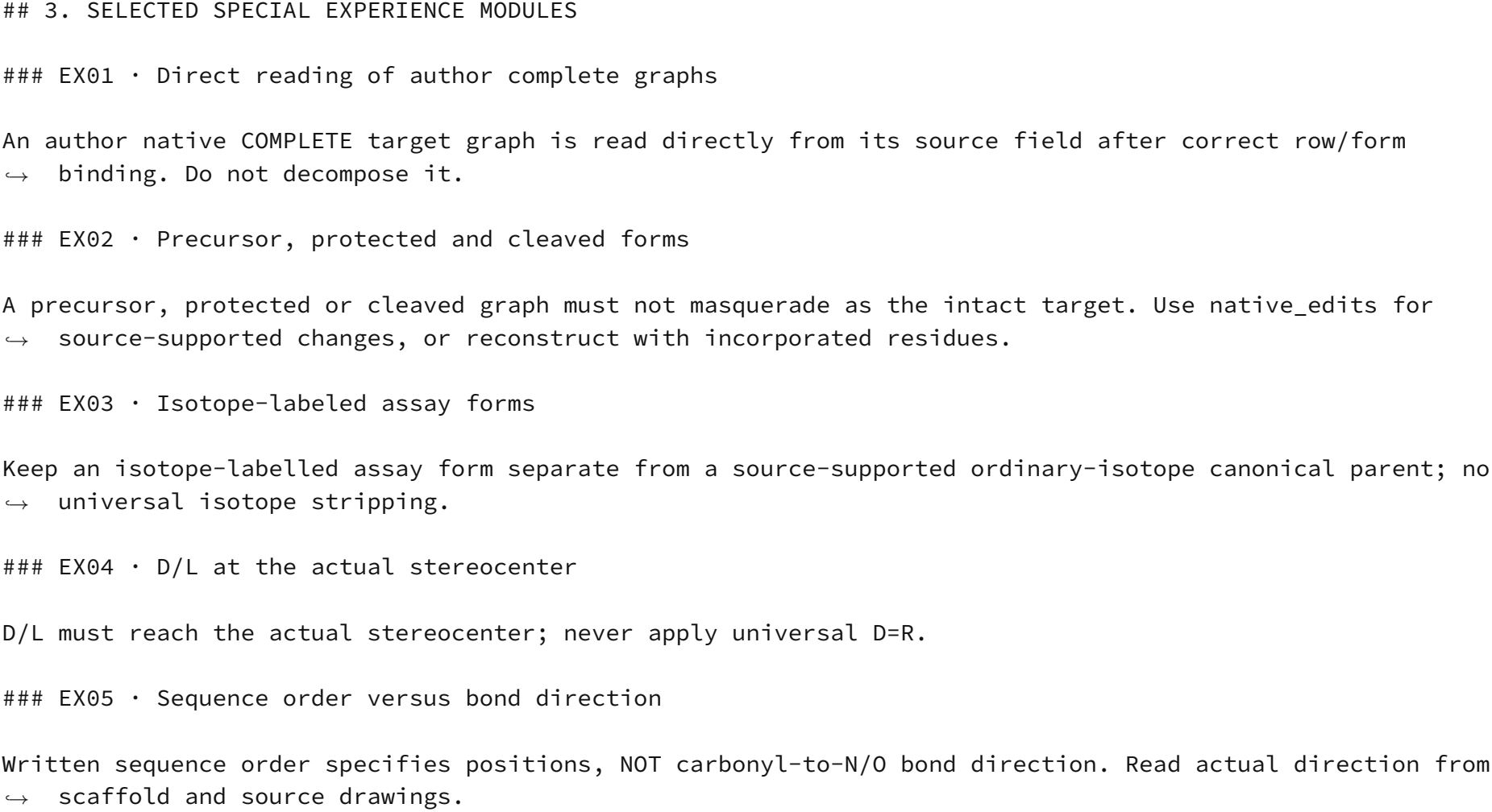
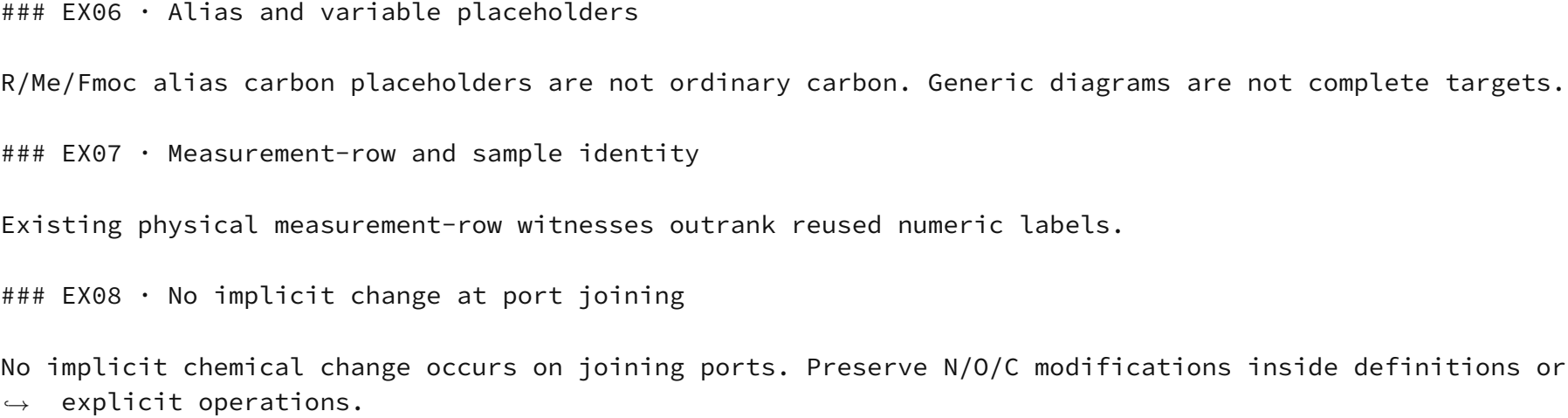

The two modules written for the stability articles (Section 2.6 of the main text) were added to this layer for the second stability run, for all ten stability articles and without selection:

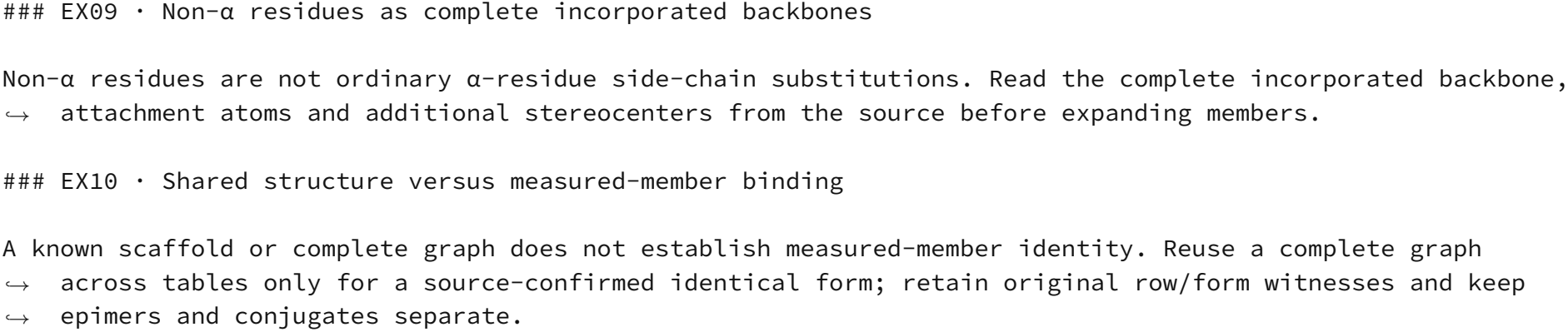

### S3.4 Single-Prompt Baseline Prompt

B-Sol and B-Astra received the same prompt and the same input: the relevant source pages of the article, located beforehand by the localization stages of the pipeline and not parsed. The record of the prompt is in Chinese; the English translation is:

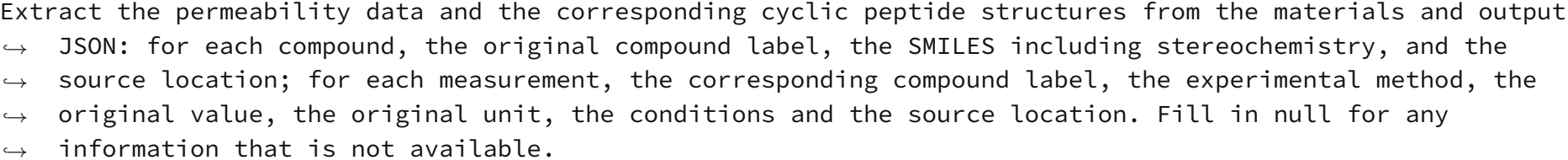

Both baselines ran at high reasoning effort and received no expert modules, MinerU.Chem candidates, earlier answers or feedback-based correction.

### S3.5 Other Stage Prompts

The prompts of document parsing, measurement extraction (including the target-property line that was changed for the solubility and stability runs), structure localization and the experience selector are released with the code at https://github.com/Yigang-Chen/CycPerm-Extract.

### S3.6 Per-Article Module Assignment

For each article, the experience selector first classified the structural evidence and then enabled the matching modules (Table S4). The classifications were recorded in Chinese and are translated here; they are the selector’s descriptions, not curated annotations. Across the 54 articles, 2 modules were enabled in 2 articles, 3 in 2, 4 in 7, 5 in 24, 6 in 18 and 7 in 1 (mean 5.1). Numbers of articles enabling each module: EX01 13, EX02 40, EX03 4, EX04 54, EX05 37, EX06 47, EX07 40, EX08 38.

**Table S4.** Structural evidence type assigned by the experience selector and expert modules enabled for each article; n, number of modules enabled.

| **Source ID** | **Set** | **Carrier** | **Structural evidence type (selector classification, translated)** | **Modules enabled** | **n** |
|---|---|---|---|---|---|
| SRC0030 | Dev | NT | Several LPE libraries and numbering schemes; tables mixing complete ring drawings and monomer models | EX01, EX02, EX04, EX06, EX07 | 5 |
| SRC0037* | Dev | NT | Isotope-coded one-bead-one-compound hexa-/heptapeptide library with unlabeled resynthesis | EX01, EX02, EX03, EX04, EX06, EX07 | 6 |
| SRC0038 | Dev | NT | Semipeptidic macrocycles with N/C-methylation and chiral tether; native table mixing precursors | EX01, EX02, EX04, EX06, EX07 | 5 |
| SRC0040* | Dev | NT | Isotope-coded lariat peptide library; native table gives the Thr-cleaved sequenced form; physical-row identity across tables | EX02, EX03, EX04, EX05, EX06, EX07, EX08 | 7 |
| SRC0041 | Dev | NT | Cyclosporin O derivatives; author complete SMILES next to NMR/activity tables | EX01, EX04, EX06, EX07 | 4 |
| SRC0055 | Dev | NT | Pyrrole/furan-linked tripeptide macrocycles; author complete SMILES and N-methyl position scan | EX01, EX02, EX04, EX06, EX07 | 5 |
| SRC0001 | Dev | Doc | D/L hexapeptide sequence library; resin-bound protected forms and linear controls | EX02, EX04, EX05, EX06, EX08 | 5 |
| SRC0008 | Dev | Doc | Cross-family set of natural cyclic peptides and depsipeptides; named members and structure references | EX04, EX07 | 2 |
| SRC0010 | Dev | Doc | Sanguinamide A side-chain/β-branching and N-methyl scan | EX04, EX06, EX08 | 3 |
| SRC0012 | Dev | Doc | Paired non-methylated and tri-N-methylated hexapeptides | EX02, EX04, EX06 | 3 |
| SRC0015 | Dev | Doc | Hexapeptide-to-peptide/peptoid hybrids; interchange of N- and α-substitution | EX04, EX05, EX06, EX08 | 4 |
| SRC0016 | Dev | Doc | Three position tables for 62 hexapeptides; N-methylation marked by grey shading | EX04, EX05, EX06, EX07, EX08 | 5 |
| SRC0018 | Dev | Doc | Oxadiazole multicomponent macrocycles; aldehyde R groups and same-peptide controls | EX02, EX04, EX05, EX06, EX07, EX08 | 6 |
| SRC0023 | Dev | Doc | CsA, residue-deleted decapeptide macrocycles and linear analogues side by side | EX02, EX04, EX05, EX06, EX07, EX08 | 6 |
| SRC0024* | Dev | Doc | Permethylated sequence libraries of different ring sizes; color-coded stereochemistry and cross-class references | EX02, EX04, EX05, EX06, EX07, EX08 | 6 |
| SRC0025 | Dev | Doc | LB-series polar pentapeptides; side-chain alkylation, Asn and D-residue substitutions | EX02, EX04, EX05, EX06, EX07, EX08 | 6 |
| SRC0027 | Dev | Doc | Bromo-Trp positional isomers and aryl-stapled bicyclic pentapeptides | EX02, EX04, EX05, EX06, EX07, EX08 | 6 |
| SRC0028 | Dev | Doc | Odoamide depsipeptide macrocycles; polyketide fragment and ring-size variation | EX02, EX04, EX05, EX06, EX07, EX08 | 6 |
| SRC0032 | Dev | Doc | Sequence table of D/L diastereomeric cyclic hexapeptides of identical composition | EX04, EX05 | 2 |
| SRC0034 | Dev | Doc | A/B decapeptide–peptoid combinatorial library; re-testing of purified compounds | EX02, EX04, EX05, EX06, EX07, EX08 | 6 |
| SRC0044 | Dev | Doc | Peptidomimetic substitutions on the cyclosporin O scaffold; protected side chains and variable general formula | EX02, EX04, EX05, EX06, EX08 | 5 |
| SRC0046 | Dev | Doc | Pye side-chain amide modifications on a shared heterochiral cyclic hexapeptide scaffold | EX02, EX04, EX05, EX06, EX08 | 5 |
| SRC0050 | Dev | Doc | Optimization of KRAS-inhibiting cyclic peptides; 11-position table next to Fmoc monomers | EX02, EX04, EX05, EX06, EX07, EX08 | 6 |
| SRC0053 | Dev | Doc | Position-by-position SAR tables of KRAS cyclic peptides; C-terminal amide and N-alkyl variants | EX02, EX04, EX05, EX06, EX07, EX08 | 6 |
| SRC0020 | Eval | NT | Aziridine linker region; same sequence with different cyclization, and linear controls | EX01, EX02, EX04, EX06, EX07 | 5 |
| SRC0022 | Eval | NT | CXCR7 macrocyclic peptide–peptoid analogues; side-chain variables and N-methylation | EX01, EX02, EX04, EX06, EX07 | 5 |
| SRC0036* | Eval | NT | Semipeptidic macrocycles with a diamine linker; stereoinversion and NMe/N-acetyl variants | EX01, EX02, EX04, EX07 | 4 |
| SRC0039 | Eval | NT | Thioether-cyclized, partially N-methylated 6–8-residue series; author complete SMILES next to a variable scaffold | EX01, EX02, EX04, EX06, EX07 | 5 |
| SRC0042 | Eval | NT | 24 cyclic decapeptides on one N-methyl scaffold; author SMILES without header and R-position substitution table | EX01, EX04, EX06, EX07 | 4 |
| SRC0043 | Eval | NT | Designed macrocycle sequence tables separated from experimental peaks and design models; 6–12-residue D/L and N-methyl library | EX02, EX04, EX05, EX07, EX08 | 5 |
| SRC0052 | Eval | NT | Isotope-coded thioether 10-unit peptide/peptidomimetic library; author ordinary-isotope complete drawings, aliases and mixed samples | EX01, EX02, EX03, EX04, EX06, EX07 | 6 |
| SRC0054 | Eval | NT | Compilation of complete drawings from several sources and scaffolds; chromatography/permeability row witnesses; unspecified stereochemistry | EX01, EX02, EX04, EX06, EX07 | 5 |
| SRC0002* | Eval | Doc | Hexa-/heptapeptide position tables; Tyr O-[14C]methyl assay form; written-direction trap | EX02, EX03, EX04, EX05, EX07, EX08 | 6 |
| SRC0003 | Eval | Doc | Positional isomers of N-methylated hexapeptides; side-chain substitutions; pseudo-native CSV in the main text | EX04, EX05, EX06, EX07, EX08 | 5 |
| SRC0004* | Eval | Doc | Shared tri-N-methyl hexapeptide scaffold with R side-chain scan | EX02, EX04, EX05, EX06, EX08 | 5 |
| SRC0006 | Eval | Doc | Linear PGLGF, monocycle 3 and bicycle 5; multicomponent cyclization | EX02, EX04, EX05, EX06, EX08 | 5 |
| SRC0007 | Eval | Doc | Danamide D/F thiazole hexapeptides; Boc/ester precursors and shared synthetic template | EX02, EX04, EX05, EX06, EX08 | 5 |
| SRC0009 | Eval | Doc | Statine and Leu-vinylogue non-standard residues in N-methyl hexapeptides | EX02, EX04, EX05, EX06, EX08 | 5 |
| SRC0011 | Eval | Doc | 1,152-member hexapeptide combinatorial library; sublibrary deconvolution and positional isomers | EX02, EX04, EX05, EX06, EX07, EX08 | 6 |
| SRC0013 | Eval | Doc | CHA/VHP/PLP enantiomer pairs; upper/lower-case sequences and N-Me sites | EX04, EX05, EX06, EX08 | 4 |
| SRC0014 | Eval | Doc | Three Leu/Pro hexapeptides; linear, resin-bound and methylated final forms | EX02, EX04, EX05, EX06, EX08 | 5 |
| SRC0017 | Eval | Doc | β-Hairpin decapeptides; turn and methylation position scan | EX04, EX05, EX06, EX08 | 4 |
| SRC0019 | Eval | Doc | 400 + 288-member combinatorial peptomer libraries; NMe/H variants and numbering across tables | EX04, EX05, EX06, EX07, EX08 | 5 |
| SRC0021 | Eval | Doc | Phepropeptin/epiphepropeptin stereoisomer series with native 3D MOL files | EX01, EX04, EX06, EX07 | 4 |
| SRC0029 | Eval | Doc | Position-by-position N-methyl scan of pentapeptide LB51; literature references | EX02, EX04, EX05, EX07, EX08 | 5 |
| SRC0031 | Eval | Doc | Orbitides; natural and D-enantiomers and site-specific N-methyl analogues | EX04, EX05, EX06, EX07, EX08 | 5 |
| SRC0033* | Eval | Doc | Polar macrocycles paired with cleavable-promoiety prodrugs | EX02, EX04, EX06, EX07, EX08 | 5 |
| SRC0035 | Eval | Doc | CP1 amide-to-ester and amide-to-NMe substitutions at each position | EX02, EX04, EX05, EX06, EX07, EX08 | 6 |
| SRC0045 | Eval | Doc | Azole-substituted macrocycles; Odz/Et ring closure, ethyl-linker stereochemistry and isomer mixtures | EX02, EX04, EX05, EX06, EX07, EX08 | 6 |
| SRC0047 | Eval | Doc | Thiazoline-cyclized peptides with amide/thioether references; one numbering for linear and cyclized forms | EX02, EX04, EX05, EX07, EX08 | 5 |
| SRC0048 | Eval | Doc | Site-specific thioamide scan of macrocycles; HDX characterization separate from PAMPA | EX04, EX05, EX06, EX07, EX08 | 5 |
| SRC0049 | Eval | Doc | Large N-alkylated peptide library cyclized through the Asp side chain; special monomers and IDs across tables | EX02, EX04, EX05, EX06, EX07, EX08 | 6 |
| SRC0051 | Eval | Doc | Mortiamide D and D-Lys/D-Arg substitutions; cyclic heptapeptides numbered by synthesis | EX02, EX04, EX05, EX06, EX07, EX08 | 6 |
| SRC0056 | Eval | Doc | BZN/BZA photodeprotection-switch macrocycles; protected forms also measured for permeability | EX02, EX04, EX05, EX06, EX07, EX08 | 6 |

## S4 Results of All Configurations

### S4.1 Evaluation Set

Table S5 gives the pooled results of all configurations on the 30 evaluation articles; Table S6 splits the structure results by carrier.

### S4.2 Development Set

The development set is the only set whose reference answers the evaluation and optimization modules read. On its 18 document articles (397 structure entries), W1 and W2 lowered overall structure accuracy from 47.61% (S3) to 35.77% and 35.52%; document coverage also fell, from 67.00% to 62.72% and 60.96% (Table S7). Adding MinerU.Chem candidates (E1 → E2) raised accuracy within covered entries on these articles from 74.47% to 92.16% and overall accuracy from 62.47% to 85.89%. Two native-table libraries, both expert-reviewed, hold 4,605 of the 5,150 development-set structure entries (3,086 and 1,519 entries), so pooled development-set values are dominated by these two articles.

**Table S5.** Evaluation-set performance of all configurations (30 articles)

|  |  | **Structure** |  |  |  |  | **Permeability** |  |
| **Configuration** | **Description** | **Coverage (%)** | **Accuracy within covered (%)** | **Overall (%)** | **K/N** | **per-article mean (%)** | **Overall (%)** | **K/N** |
|---|---|---|---|---|---|---|---|---|
| S0 | Initial workflow | 56.25 | 91.30 | 51.36 | 1,060/2,064 | 57.6 | 89.43 | 1,996/2,232 |
| S1 | +Non-natural monomers | 64.97 | 90.16 | 58.58 | 1,209/2,064 | 65.3 | 92.70 | 2,069/2,232 |
| S2 | +Full-SMILES route | 70.45 | 86.31 | 60.80 | 1,255/2,064 | 72.0 | 94.49 | 2,109/2,232 |
| S3 | Four-stage workflow | 70.54 | 91.00 | 64.20 | 1,325/2,064 | 72.6 | 95.25 | 2,126/2,232 |
| W1 | Unified rebuild | 89.34 | 68.93 | 61.58 | 1,271/2,064 | 54.6 | 95.52 | 2,132/2,232 |
| W2 | Family-level rebuild | 87.16 | 68.32 | 59.54 | 1,229/2,064 | 55.7 | 95.52 | 2,132/2,232 |
| E1 | Expert-Guided Adaptive Context | 93.41 | 98.24 | 91.76 | 1,894/2,064 | 89.8 | 95.52 | 2,132/2,232 |
| E2 | +MinerU.Chem (final) | 93.36 | 98.70 | 92.15 | 1,902/2,064 | 91.4 | 95.52 | 2,132/2,232 |
| E2-all | E2 with all eight modules injected | 93.17 | 97.66 | 90.99 | 1,878/2,064 | 83.0 | 95.52 | 2,132/2,232 |
| B-Sol | Single-prompt baseline, GPT-5.6 Sol | 82.32 | 62.63 | 51.55 | 1,064/2,064 | 57.7 | 93.10 | 2,078/2,232 |
| B-Astra | Single-prompt baseline, GPT-6 Astra | 92.34 | 78.96 | 72.92 | 1,505/2,064 | 80.2 | 95.52 | 2,132/2,232 |

S0–S3, self-evolution trunk; W1–W2, workflow-refinement branch; E1–E2, expert-guided branch (E2, final); E2-all, E2 with all eight expert modules injected into every article; B-Sol and B-Astra, single-prompt baselines with GPT-5.6 Sol and GPT-6 Astra.
Coverage = C/N; Accuracy within covered = K/C; Overall = K/N, pooled over entries. Per-article mean = unweighted mean of per-article K/N.
After S3, structure extraction and the central agent used GPT-6 Astra; the other stages kept GPT-5.6 Sol.
Each configuration was run once.

**Table S6.** Evaluation set (30 articles; 8 native-table, 22 document): structure results by carrier and permeability. Str., structure.

| **Configuration** | **Str. cov-erage (%)** | **Str. accuracy within covered (%)** | **Str. overall (%)** | **Str. K/N** | **Str. per-article mean (%)** | **Native-table str. overall (%)** | **Document str. coverage (%)** | **Document str. accuracy within covered (%)** | **Document str. overall (%)** | **Permeability overall (%)** |
|---|---|---|---|---|---|---|---|---|---|---|
| S0 | 56.25 | 91.30 | 51.36 | 1,060/2,064 | 57.6 | 86.46 | 43.84 | 87.76 | 38.48 | 89.43 |
| S1 | 64.97 | 90.16 | 58.58 | 1,209/2,064 | 65.3 | 87.73 | 55.70 | 85.97 | 47.88 | 92.70 |
| S2 | 70.45 | 86.31 | 60.80 | 1,255/2,064 | 72.0 | 96.21 | 60.66 | 78.82 | 47.81 | 94.49 |
| S3 | 70.54 | 91.00 | 64.20 | 1,325/2,064 | 72.6 | 98.74 | 60.07 | 85.78 | 51.52 | 95.25 |
| W1 | 89.34 | 68.93 | 61.58 | 1,271/2,064 | 54.6 | 81.23 | 88.81 | 61.22 | 54.37 | 95.52 |
| W2 | 87.16 | 68.32 | 59.54 | 1,229/2,064 | 55.7 | 83.03 | 85.30 | 59.70 | 50.93 | 95.52 |
| E1 | 93.41 | 98.24 | 91.76 | 1,894/2,064 | 89.8 | 97.29 | 91.59 | 97.98 | 89.74 | 95.52 |
| E2 | 93.36 | 98.70 | 92.15 | 1,902/2,064 | 91.4 | 97.29 | 91.52 | 98.63 | 90.26 | 95.52 |
| E2-all | 93.17 | 97.66 | 90.99 | 1,878/2,064 | 83.0 | 97.29 | 91.26 | 97.17 | 88.68 | 95.52 |
| B-Sol | 82.32 | 62.63 | 51.55 | 1,064/2,064 | 57.7 | 87.91 | 77.22 | 49.49 | 38.21 | 93.10 |
| B-Astra | 92.34 | 78.96 | 72.92 | 1,505/2,064 | 80.2 | 96.75 | 90.20 | 71.15 | 64.17 | 95.52 |

**Table S7.**
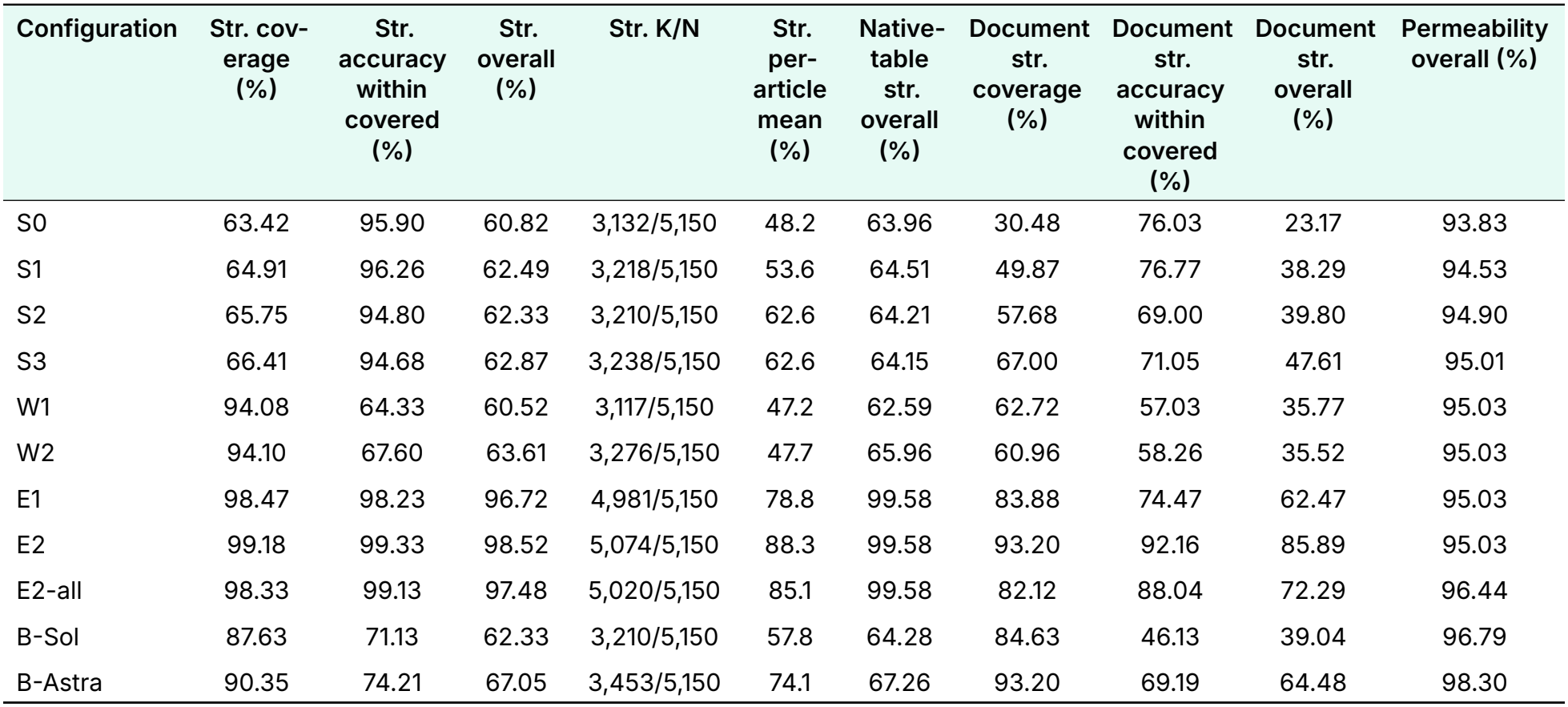
Development set (24 articles; 6 native-table, 18 document). Str., structure.

### S4.3 Full Benchmark

Table S8 gives the results of all configurations on the 54 articles.

**Table S8.** All 54 articles (14 native-table, 40 document). Str., structure.

| **Configuration** | **Str. cov-erage (%)** | **Str. accuracy within covered (%)** | **Str. overall (%)** | **Str. K/N** | **Str. per-article mean (%)** | **Native-table str. overall (%)** | **Document str. coverage (%)** | **Document str. accuracy within covered (%)** | **Document str. overall (%)** | **Permeability overall (%)** |
|---|---|---|---|---|---|---|---|---|---|---|
| S0 | 61.37 | 94.69 | 58.11 | 4,192/7,214 | 53.4 | 66.31 | 41.06 | 85.95 | 35.29 | 92.54 |
| S1 | 64.93 | 94.51 | 61.37 | 4,427/7,214 | 60.1 | 66.93 | 54.48 | 84.22 | 45.88 | 94.00 |
| S2 | 67.09 | 92.25 | 61.89 | 4,465/7,214 | 67.8 | 67.55 | 60.04 | 76.86 | 46.15 | 94.78 |
| S3 | 67.59 | 93.58 | 63.25 | 4,563/7,214 | 68.1 | 67.76 | 61.51 | 82.44 | 50.71 | 95.08 |
| W1 | 92.72 | 65.60 | 60.83 | 4,388/7,214 | 51.3 | 64.54 | 83.38 | 60.57 | 50.50 | 95.18 |
| W2 | 92.11 | 67.80 | 62.45 | 4,505/7,214 | 52.2 | 67.74 | 80.23 | 59.48 | 47.72 | 95.18 |
| E1 | 97.02 | 98.23 | 95.30 | 6,875/7,214 | 84.9 | 99.34 | 89.98 | 93.41 | 84.06 | 95.18 |
| E2 | 97.52 | 99.16 | 96.70 | 6,976/7,214 | 90.0 | 99.34 | 91.87 | 97.26 | 89.36 | 95.18 |
| E2-all | 96.85 | 98.73 | 95.62 | 6,898/7,214 | 83.9 | 99.34 | 89.36 | 95.42 | 85.26 | 96.17 |
| B-Sol | 86.11 | 68.80 | 59.25 | 4,274/7,214 | 57.7 | 66.74 | 78.76 | 48.74 | 38.38 | 95.71 |
| B-Astra | 90.92 | 75.59 | 68.73 | 4,958/7,214 | 77.5 | 70.34 | 90.82 | 70.73 | 64.24 | 97.48 |

### S4.4 Permeability by Carrier

The permeability shortfall of the pipeline is one of coverage, not accuracy (accuracy within covered entries 99.95% for E2 on the evaluation set and 99.97% on all 54 articles; Table 2 of the main text). The pipeline extracts only cyclic peptides with a reported structure, whereas the reference also contains linear peptides and other entries outside this scope; the uncovered entries were not classified by cause (Section S6, item 8). Table S9 gives permeability results by set and carrier.

**Table S9.**
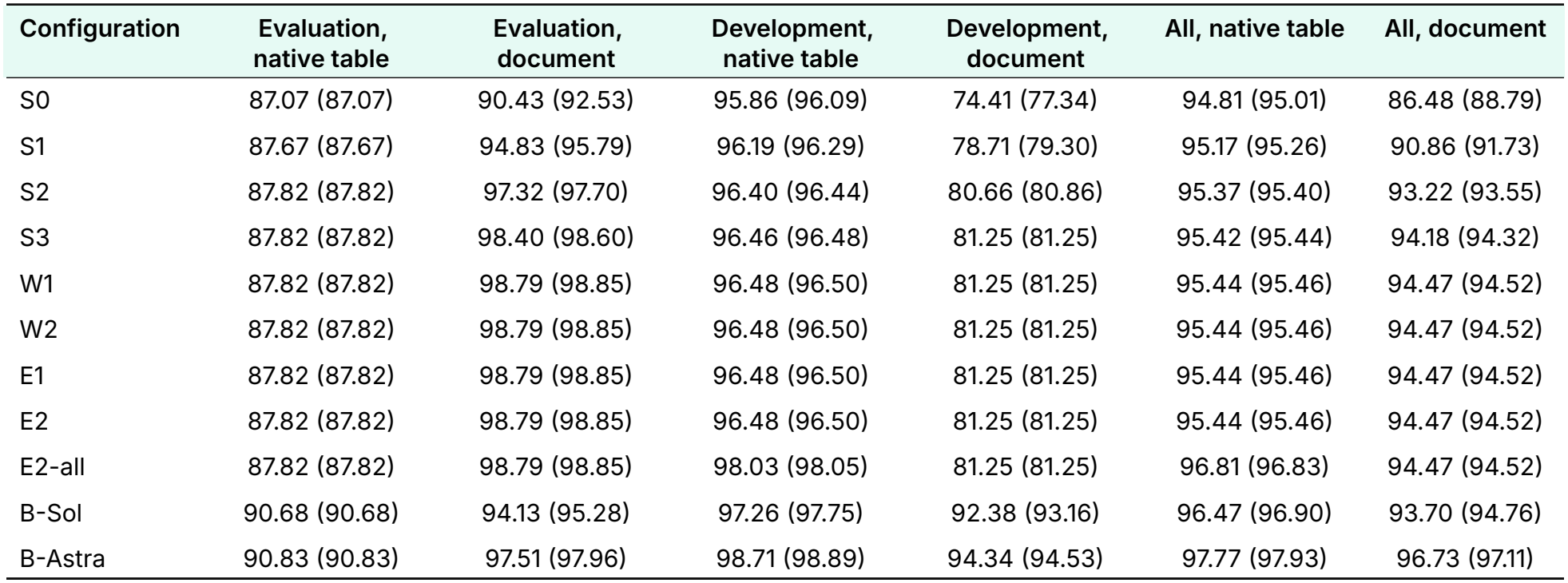
Permeability overall accuracy (K/N, %) by set and carrier, with coverage (C/N, %) in parentheses.

### S4.5 Per-Article Results

Tables S10 and S11 give, for every article and configuration, the number of correct entries K and covered entries C as K/C, with the number of reference entries N. These are the data from which all pooled values, per-article means and better/worse counts in the main text and this Supporting Information were computed.

**Table S10.** Per-article structure results (K/C) of all configurations; N, structure reference entries.

| **Source ID** | **Set** | **Carrier** | **N** | **S0** | **S1** | **S2** | **S3** | **W1** | **W2** | **E1** | **E2** | **E2-all** | **B-Sol** | **B-Astra** |
|---|---|---|---|---|---|---|---|---|---|---|---|---|---|---|
| SRC0030 | Dev | NT | 81 | 76/80 | 77/80 | 77/81 | 77/81 | 2/2 | 10/10 | 77/81 | 77/81 | 77/81 | 74/79 | 77/81 |
| SRC0037* | Dev | NT | 3,086 | 2,909/3,009 | 2,934/3,009 | 2,909/3,009 | 2,909/3,009 | 2,909/3,009 | 2,909/3,009 | 3,071/3,071 | 3,071/3,071 | 3,071/3,071 | 2,909/3,009 | 3,023/3,053 |
| SRC0038 | Dev | NT | 42 | 40/41 | 40/41 | 42/42 | 39/39 | 42/42 | 42/42 | 42/42 | 42/42 | 42/42 | 42/42 | 42/42 |
| SRC0040* | Dev | NT | 1,519 | 0/0 | 0/0 | 0/0 | 0/0 | 0/1,519 | 152/1,519 | 1,519/1,519 | 1,519/1,519 | 1,519/1,519 | 8/1,025 | 30/1,082 |
| SRC0041 | Dev | NT | 5 | 5/5 | 5/5 | 4/5 | 4/5 | 2/4 | 2/4 | 4/5 | 4/5 | 4/5 | 5/5 | 5/5 |
| SRC0055 | Dev | NT | 20 | 10/10 | 10/10 | 20/20 | 20/20 | 20/20 | 20/20 | 20/20 | 20/20 | 20/20 | 17/17 | 20/20 |
| SRC0001 | Dev | Doc | 10 | 8/9 | 9/10 | 9/10 | 9/9 | 9/9 | 8/8 | 9/9 | 9/9 | 9/9 | 8/9 | 9/10 |
| SRC0008 | Dev | Doc | 34 | 16/17 | 16/17 | 16/17 | 16/17 | 1/12 | 1/12 | 7/18 | 18/26 | 7/17 | 16/27 | 20/29 |
| SRC0010 | Dev | Doc | 17 | 0/0 | 0/0 | 7/9 | 17/17 | 2/2 | 2/2 | 17/17 | 17/17 | 17/17 | 8/16 | 16/17 |
| SRC0012 | Dev | Doc | 2 | 2/2 | 2/2 | 2/2 | 1/1 | 1/2 | 1/2 | 2/2 | 2/2 | 2/2 | 2/2 | 2/2 |
| SRC0015 | Dev | Doc | 13 | 0/0 | 12/13 | 12/13 | 12/13 | 7/13 | 8/13 | 12/13 | 13/13 | 13/13 | 5/12 | 11/13 |
| SRC0016 | Dev | Doc | 62 | 2/2 | 8/10 | 8/10 | 8/12 | 10/14 | 12/14 | 23/25 | 55/59 | 12/19 | 25/59 | 58/61 |
| SRC0018 | Dev | Doc | 12 | 6/7 | 6/7 | 6/7 | 6/7 | 5/7 | 5/8 | 5/9 | 0/4 | 5/9 | 6/10 | 7/10 |
| SRC0023 | Dev | Doc | 2 | 2/2 | 1/1 | 2/2 | 1/1 | 1/1 | 1/1 | 2/2 | 2/2 | 2/2 | 2/2 | 2/2 |
| SRC0024* | Dev | Doc | 21 | 8/19 | 8/19 | 8/19 | 8/19 | 11/21 | 12/21 | 8/19 | 8/19 | 8/19 | 8/21 | 8/21 |
| SRC0025 | Dev | Doc | 19 | 6/18 | 6/19 | 6/19 | 0/19 | 13/17 | 12/17 | 18/18 | 18/18 | 18/18 | 6/18 | 8/19 |
| SRC0027 | Dev | Doc | 4 | 2/2 | 3/3 | 4/4 | 4/4 | 4/4 | 4/4 | 4/4 | 4/4 | 4/4 | 2/3 | 4/4 |
| SRC0028 | Dev | Doc | 7 | 4/4 | 0/0 | 7/7 | 7/7 | 0/3 | 0/3 | 7/7 | 7/7 | 7/7 | 4/6 | 6/7 |
| SRC0032 | Dev | Doc | 8 | 7/8 | 7/8 | 7/8 | 8/8 | 8/8 | 8/8 | 8/8 | 8/8 | 8/8 | 8/8 | 8/8 |
| SRC0034 | Dev | Doc | 36 | 1/1 | 0/0 | 14/18 | 0/0 | 3/25 | 3/23 | 0/36 | 34/36 | 30/36 | 4/23 | 7/26 |
| SRC0044 | Dev | Doc | 24 | 1/1 | 6/9 | 0/24 | 1/24 | 0/7 | 0/6 | 1/21 | 21/21 | 20/21 | 3/16 | 5/23 |
| SRC0046 | Dev | Doc | 52 | 1/1 | 42/52 | 41/51 | 52/52 | 39/52 | 38/52 | 52/52 | 52/52 | 52/52 | 21/49 | 41/51 |
| SRC0050 | Dev | Doc | 38 | 17/19 | 17/19 | 0/0 | 22/38 | 21/24 | 19/22 | 37/37 | 37/37 | 37/37 | 17/30 | 23/37 |
| SRC0053 | Dev | Doc | 36 | 9/9 | 9/9 | 9/9 | 17/18 | 7/28 | 7/26 | 36/36 | 36/36 | 36/36 | 10/25 | 21/30 |
| SRC0020 | Eval | NT | 18 | 18/18 | 18/18 | 18/18 | 18/18 | 17/17 | 17/17 | 18/18 | 18/18 | 18/18 | 17/18 | 18/18 |
| SRC0022 | Eval | NT | 14 | 14/14 | 14/14 | 14/14 | 14/14 | 14/14 | 14/14 | 14/14 | 14/14 | 14/14 | 14/14 | 14/14 |
| SRC0036* | Eval | NT | 47 | 45/47 | 46/47 | 47/47 | 47/47 | 4/4 | 8/8 | 47/47 | 47/47 | 47/47 | 45/47 | 47/47 |
| SRC0039 | Eval | NT | 27 | 24/26 | 27/27 | 24/26 | 27/27 | 11/26 | 13/26 | 26/26 | 26/26 | 26/26 | 25/27 | 26/27 |
| SRC0042 | Eval | NT | 24 | 23/24 | 23/24 | 24/24 | 24/24 | 2/24 | 4/24 | 24/24 | 24/24 | 24/24 | 22/24 | 23/24 |
| SRC0043 | Eval | NT | 136 | 84/89 | 84/89 | 124/125 | 135/135 | 120/134 | 122/134 | 128/132 | 128/132 | 128/132 | 93/122 | 125/130 |
| SRC0052 | Eval | NT | 234 | 220/228 | 222/228 | 228/230 | 228/230 | 228/230 | 228/234 | 230/232 | 230/232 | 230/232 | 220/228 | 230/230 |
| SRC0054 | Eval | NT | 54 | 51/53 | 52/53 | 54/54 | 54/54 | 54/54 | 54/54 | 52/52 | 52/52 | 52/52 | 51/53 | 53/54 |
| SRC0002* | Eval | Doc | 11 | 0/0 | 0/0 | 2/11 | 0/11 | 0/11 | 1/11 | 11/11 | 11/11 | 11/11 | 0/11 | 0/11 |
| SRC0003 | Eval | Doc | 10 | 0/0 | 3/4 | 8/10 | 8/10 | 2/9 | 2/9 | 8/8 | 8/8 | 7/8 | 4/10 | 7/10 |
| SRC0004* | Eval | Doc | 16 | 6/16 | 7/16 | 7/16 | 0/16 | 9/16 | 10/16 | 15/16 | 16/16 | 16/16 | 0/16 | 16/16 |
| SRC0006 | Eval | Doc | 2 | 1/1 | 1/1 | 1/1 | 1/1 | 2/2 | 2/2 | 1/1 | 1/1 | 1/1 | 1/2 | 1/2 |
| SRC0007 | Eval | Doc | 4 | 4/4 | 4/4 | 4/4 | 4/4 | 3/4 | 3/4 | 3/3 | 3/3 | 2/2 | 3/4 | 4/4 |
| SRC0009 | Eval | Doc | 16 | 0/0 | 11/15 | 12/16 | 10/15 | 0/1 | 0/1 | 13/14 | 13/14 | 13/14 | 6/14 | 10/15 |
| SRC0011 | Eval | Doc | 18 | 16/18 | 16/18 | 16/18 | 18/18 | 17/18 | 17/18 | 17/18 | 18/18 | 18/18 | 15/17 | 17/18 |
| SRC0013 | Eval | Doc | 10 | 9/10 | 9/10 | 9/10 | 10/10 | 7/9 | 7/9 | 9/10 | 9/10 | 10/10 | 8/9 | 10/10 |
| SRC0014 | Eval | Doc | 3 | 1/3 | 1/3 | 1/3 | 0/3 | 0/3 | 0/3 | 3/3 | 3/3 | 3/3 | 1/3 | 1/3 |
| SRC0017 | Eval | Doc | 15 | 13/15 | 14/15 | 14/15 | 15/15 | 4/7 | 5/7 | 14/15 | 14/15 | 14/15 | 11/14 | 14/15 |
| SRC0019 | Eval | Doc | 688 | 311/352 | 421/490 | 552/688 | 607/687 | 452/688 | 425/681 | 688/688 | 687/688 | 687/688 | 293/532 | 567/667 |
| SRC0021 | Eval | Doc | 8 | 7/8 | 7/8 | 7/8 | 8/8 | 1/8 | 1/8 | 4/7 | 7/7 | 4/7 | 6/7 | 7/8 |
| SRC0029 | Eval | Doc | 6 | 2/6 | 2/6 | 2/6 | 0/4 | 6/6 | 6/6 | 5/5 | 5/5 | 5/5 | 2/6 | 3/6 |
| SRC0031 | Eval | Doc | 10 | 9/10 | 9/10 | 9/10 | 10/10 | 8/10 | 7/9 | 10/10 | 10/10 | 1/10 | 8/9 | 10/10 |
| SRC0033* | Eval | Doc | 26 | 12/14 | 16/19 | 24/26 | 23/26 | 19/26 | 17/26 | 25/26 | 25/26 | 25/26 | 11/21 | 21/25 |
| SRC0035 | Eval | Doc | 11 | 8/8 | 8/8 | 8/8 | 11/11 | 6/11 | 7/11 | 11/11 | 11/11 | 11/11 | 8/10 | 11/11 |
| SRC0045 | Eval | Doc | 11 | 4/4 | 5/6 | 4/11 | 7/7 | 1/5 | 1/6 | 7/11 | 7/11 | 7/11 | 4/8 | 7/10 |
| SRC0047 | Eval | Doc | 12 | 0/0 | 2/3 | 5/6 | 10/12 | 4/7 | 4/7 | 12/12 | 12/12 | 12/12 | 4/11 | 9/12 |
| SRC0048 | Eval | Doc | 36 | 14/14 | 20/22 | 27/36 | 27/27 | 25/35 | 23/32 | 36/36 | 36/36 | 36/36 | 15/29 | 27/33 |
| SRC0049 | Eval | Doc | 584 | 163/176 | 163/176 | 0/0 | 0/0 | 248/452 | 223/409 | 452/467 | 456/466 | 448/463 | 173/421 | 217/464 |
| SRC0051 | Eval | Doc | 3 | 1/3 | 1/3 | 0/3 | 0/3 | 2/3 | 2/3 | 3/3 | 3/3 | 0/3 | 0/3 | 3/3 |
| SRC0056 | Eval | Doc | 10 | 0/0 | 3/4 | 10/10 | 9/9 | 5/10 | 6/10 | 8/8 | 8/8 | 8/8 | 4/9 | 7/9 |

**Table S11.** Per-article permeability results (K/C) of all configurations; N, permeability reference entries.

| **Source ID** | **Set** | **Carrier** | **N** | **S0** | **S1** | **S2** | **S3** | **W1** | **W2** | **E1** | **E2** | **E2-all** | **B-Sol** | **B-Astra** |
|---|---|---|---|---|---|---|---|---|---|---|---|---|---|---|
| SRC0030 | Dev | NT | 152 | 72/72 | 72/72 | 72/72 | 72/72 | 72/72 | 72/72 | 72/72 | 72/72 | 72/72 | 122/123 | 124/124 |
| SRC0037* | Dev | NT | 3,086 | 3,052/3,059 | 3,061/3,065 | 3,067/3,069 | 3,069/3,070 | 3,070/3,071 | 3,070/3,071 | 3,070/3,071 | 3,070/3,071 | 3,070/3,071 | 3,016/3,031 | 3,061/3,067 |
| SRC0038 | Dev | NT | 78 | 2/2 | 2/2 | 2/2 | 2/2 | 2/2 | 2/2 | 2/2 | 2/2 | 78/78 | 78/78 | 78/78 |
| SRC0040* | Dev | NT | 1,528 | 1,519/1,522 | 1,524/1,525 | 1,527/1,527 | 1,528/1,528 | 1,528/1,528 | 1,528/1,528 | 1,528/1,528 | 1,528/1,528 | 1,528/1,528 | 1,495/1,503 | 1,518/1,521 |
| SRC0041 | Dev | NT | 10 | 10/10 | 10/10 | 10/10 | 10/10 | 10/10 | 10/10 | 10/10 | 10/10 | 10/10 | 10/10 | 10/10 |
| SRC0055 | Dev | NT | 30 | 27/28 | 29/29 | 30/30 | 30/30 | 30/30 | 30/30 | 30/30 | 30/30 | 30/30 | 29/29 | 30/30 |
| SRC0001 | Dev | Doc | 10 | 9/9 | 10/10 | 10/10 | 10/10 | 10/10 | 10/10 | 10/10 | 10/10 | 10/10 | 10/10 | 10/10 |
| SRC0008 | Dev | Doc | 34 | 21/22 | 22/22 | 23/23 | 23/23 | 23/23 | 23/23 | 23/23 | 23/23 | 23/23 | 29/29 | 30/30 |
| SRC0010 | Dev | Doc | 34 | 32/33 | 33/33 | 34/34 | 34/34 | 34/34 | 34/34 | 34/34 | 34/34 | 34/34 | 34/34 | 34/34 |
| SRC0012 | Dev | Doc | 4 | 4/4 | 4/4 | 4/4 | 4/4 | 4/4 | 4/4 | 4/4 | 4/4 | 4/4 | 4/4 | 4/4 |
| SRC0015 | Dev | Doc | 13 | 12/12 | 13/13 | 13/13 | 13/13 | 13/13 | 13/13 | 13/13 | 13/13 | 13/13 | 13/13 | 13/13 |
| SRC0016 | Dev | Doc | 124 | 106/109 | 112/113 | 115/115 | 116/116 | 116/116 | 116/116 | 116/116 | 116/116 | 116/116 | 116/118 | 119/120 |
| SRC0018 | Dev | Doc | 12 | 9/9 | 9/9 | 9/9 | 9/9 | 9/9 | 9/9 | 9/9 | 9/9 | 9/9 | 11/11 | 11/11 |
| SRC0023 | Dev | Doc | 2 | 2/2 | 2/2 | 2/2 | 2/2 | 2/2 | 2/2 | 2/2 | 2/2 | 2/2 | 2/2 | 2/2 |
| SRC0024* | Dev | Doc | 42 | 19/20 | 20/20 | 21/21 | 21/21 | 21/21 | 21/21 | 21/21 | 21/21 | 21/21 | 42/42 | 42/42 |
| SRC0025 | Dev | Doc | 21 | 19/19 | 20/20 | 20/20 | 20/20 | 20/20 | 20/20 | 20/20 | 20/20 | 20/20 | 20/20 | 21/21 |
| SRC0027 | Dev | Doc | 4 | 4/4 | 4/4 | 4/4 | 4/4 | 4/4 | 4/4 | 4/4 | 4/4 | 4/4 | 4/4 | 4/4 |
| SRC0028 | Dev | Doc | 7 | 7/7 | 7/7 | 7/7 | 7/7 | 7/7 | 7/7 | 7/7 | 7/7 | 7/7 | 7/7 | 7/7 |
| SRC0032 | Dev | Doc | 8 | 8/8 | 8/8 | 8/8 | 8/8 | 8/8 | 8/8 | 8/8 | 8/8 | 8/8 | 8/8 | 8/8 |
| SRC0034 | Dev | Doc | 42 | 38/39 | 41/41 | 41/41 | 42/42 | 42/42 | 42/42 | 42/42 | 42/42 | 42/42 | 40/41 | 42/42 |
| SRC0044 | Dev | Doc | 24 | 19/20 | 20/20 | 21/21 | 21/21 | 21/21 | 21/21 | 21/21 | 21/21 | 21/21 | 22/22 | 23/23 |
| SRC0046 | Dev | Doc | 57 | 3/8 | 7/9 | 8/9 | 9/9 | 9/9 | 9/9 | 9/9 | 9/9 | 9/9 | 38/39 | 40/40 |
| SRC0050 | Dev | Doc | 38 | 35/36 | 36/36 | 37/37 | 37/37 | 37/37 | 37/37 | 37/37 | 37/37 | 37/37 | 37/37 | 37/37 |
| SRC0053 | Dev | Doc | 36 | 34/35 | 35/35 | 36/36 | 36/36 | 36/36 | 36/36 | 36/36 | 36/36 | 36/36 | 36/36 | 36/36 |
| SRC0020 | Eval | NT | 18 | 17/17 | 17/17 | 18/18 | 18/18 | 18/18 | 18/18 | 18/18 | 18/18 | 18/18 | 18/18 | 18/18 |
| SRC0022 | Eval | NT | 14 | 0/0 | 0/0 | 0/0 | 0/0 | 0/0 | 0/0 | 0/0 | 0/0 | 0/0 | 9/9 | 9/9 |
| SRC0036* | Eval | NT | 86 | 85/85 | 85/85 | 85/85 | 85/85 | 85/85 | 85/85 | 85/85 | 85/85 | 85/85 | 85/85 | 85/85 |
| SRC0039 | Eval | NT | 38 | 22/22 | 23/23 | 23/23 | 23/23 | 23/23 | 23/23 | 23/23 | 23/23 | 23/23 | 32/32 | 33/33 |
| SRC0042 | Eval | NT | 24 | 23/23 | 24/24 | 24/24 | 24/24 | 24/24 | 24/24 | 24/24 | 24/24 | 24/24 | 24/24 | 24/24 |
| SRC0043 | Eval | NT | 173 | 145/145 | 146/146 | 146/146 | 146/146 | 146/146 | 146/146 | 146/146 | 146/146 | 146/146 | 146/146 | 146/146 |
| SRC0052 | Eval | NT | 258 | 235/235 | 236/236 | 236/236 | 236/236 | 236/236 | 236/236 | 236/236 | 236/236 | 236/236 | 236/236 | 236/236 |
| SRC0054 | Eval | NT | 54 | 52/52 | 52/52 | 52/52 | 52/52 | 52/52 | 52/52 | 52/52 | 52/52 | 52/52 | 53/53 | 53/53 |
| **Source ID** | **Set** | **Carrier** | **N** | **S0** | **S1** | **S2** | **S3** | **W1** | **W2** | **E1** | **E2** | **E2-all** | **B-Sol** | **B-Astra** |
| SRC0002* | Eval | Doc | 11 | 11/11 | 11/11 | 11/11 | 11/11 | 11/11 | 11/11 | 11/11 | 11/11 | 11/11 | 11/11 | 11/11 |
| SRC0003 | Eval | Doc | 10 | 9/9 | 9/9 | 9/9 | 9/9 | 9/9 | 9/9 | 9/9 | 9/9 | 9/9 | 10/10 | 10/10 |
| SRC0004* | Eval | Doc | 20 | 19/19 | 20/20 | 20/20 | 20/20 | 20/20 | 20/20 | 20/20 | 20/20 | 20/20 | 20/20 | 20/20 |
| SRC0006 | Eval | Doc | 2 | 1/1 | 1/1 | 1/1 | 1/1 | 1/1 | 1/1 | 1/1 | 1/1 | 1/1 | 2/2 | 2/2 |
| SRC0007 | Eval | Doc | 4 | 4/4 | 4/4 | 4/4 | 4/4 | 4/4 | 4/4 | 4/4 | 4/4 | 4/4 | 4/4 | 4/4 |
| SRC0009 | Eval | Doc | 26 | 13/13 | 14/14 | 14/14 | 14/14 | 14/14 | 14/14 | 14/14 | 14/14 | 14/14 | 21/21 | 22/22 |
| SRC0011 | Eval | Doc | 18 | 17/17 | 17/17 | 18/18 | 18/18 | 18/18 | 18/18 | 18/18 | 18/18 | 18/18 | 18/18 | 18/18 |
| SRC0013 | Eval | Doc | 20 | 19/19 | 20/20 | 20/20 | 20/20 | 20/20 | 20/20 | 20/20 | 20/20 | 20/20 | 20/20 | 20/20 |
| SRC0014 | Eval | Doc | 3 | 3/3 | 3/3 | 3/3 | 3/3 | 3/3 | 3/3 | 3/3 | 3/3 | 3/3 | 3/3 | 3/3 |
| SRC0017 | Eval | Doc | 15 | 14/14 | 15/15 | 15/15 | 15/15 | 15/15 | 15/15 | 15/15 | 15/15 | 15/15 | 15/15 | 15/15 |
| SRC0019 | Eval | Doc | 696 | 632/648 | 664/672 | 683/686 | 693/694 | 696/696 | 696/696 | 696/696 | 696/696 | 696/696 | 652/662 | 678/682 |
| SRC0021 | Eval | Doc | 8 | 8/8 | 8/8 | 8/8 | 8/8 | 8/8 | 8/8 | 8/8 | 8/8 | 8/8 | 8/8 | 8/8 |
| SRC0029 | Eval | Doc | 6 | 5/5 | 5/5 | 5/5 | 5/5 | 5/5 | 5/5 | 5/5 | 5/5 | 5/5 | 6/6 | 6/6 |
| SRC0031 | Eval | Doc | 20 | 19/19 | 19/19 | 20/20 | 20/20 | 20/20 | 20/20 | 20/20 | 20/20 | 20/20 | 20/20 | 20/20 |
| SRC0033* | Eval | Doc | 26 | 23/24 | 25/25 | 26/26 | 26/26 | 26/26 | 26/26 | 26/26 | 26/26 | 26/26 | 25/25 | 26/26 |
| SRC0035 | Eval | Doc | 11 | 9/10 | 10/10 | 11/11 | 11/11 | 11/11 | 11/11 | 11/11 | 11/11 | 11/11 | 10/10 | 10/10 |
| SRC0045 | Eval | Doc | 11 | 11/11 | 11/11 | 11/11 | 11/11 | 11/11 | 11/11 | 11/11 | 11/11 | 11/11 | 11/11 | 11/11 |
| SRC0047 | Eval | Doc | 12 | 11/11 | 12/12 | 12/12 | 12/12 | 12/12 | 12/12 | 12/12 | 12/12 | 12/12 | 12/12 | 12/12 |
| SRC0048 | Eval | Doc | 48 | 48/48 | 48/48 | 48/48 | 48/48 | 48/48 | 48/48 | 48/48 | 48/48 | 48/48 | 48/48 | 48/48 |
| SRC0049 | Eval | Doc | 584 | 530/544 | 558/564 | 574/576 | 581/582 | 584/584 | 584/584 | 584/584 | 584/584 | 584/584 | 545/553 | 570/573 |
| SRC0051 | Eval | Doc | 6 | 3/4 | 4/5 | 4/5 | 4/5 | 4/5 | 4/5 | 4/5 | 4/5 | 4/5 | 5/5 | 5/5 |
| SRC0056 | Eval | Doc | 10 | 8/8 | 8/8 | 8/8 | 8/8 | 8/8 | 8/8 | 8/8 | 8/8 | 8/8 | 9/9 | 9/9 |

### S4.6 Extension Runs

Table S12 gives the per-article results of the ten new permeability articles, the ten solubility articles and the ten stability articles (Sections 2.6 and 3.7 of the main text).

**Table S12.**
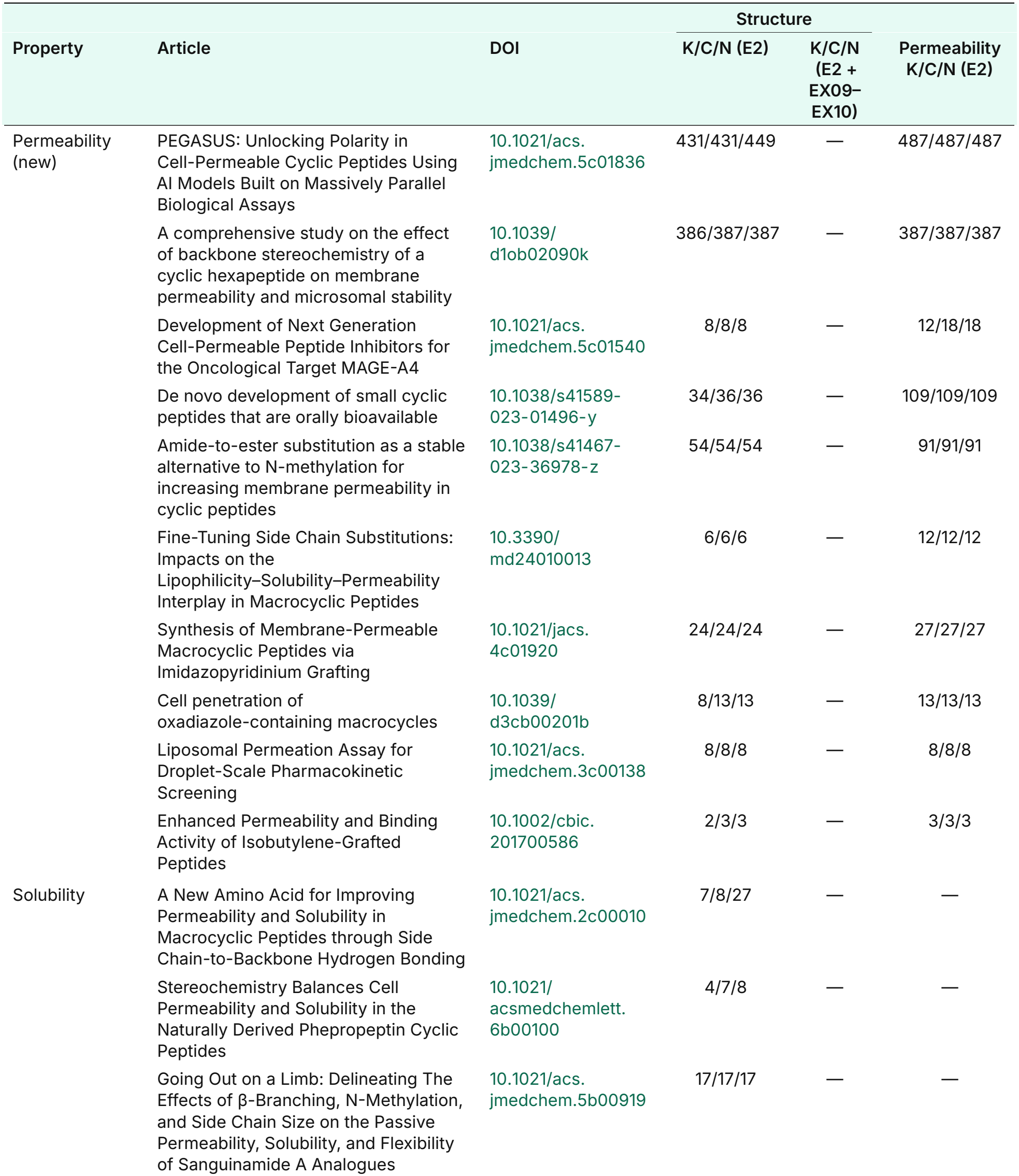
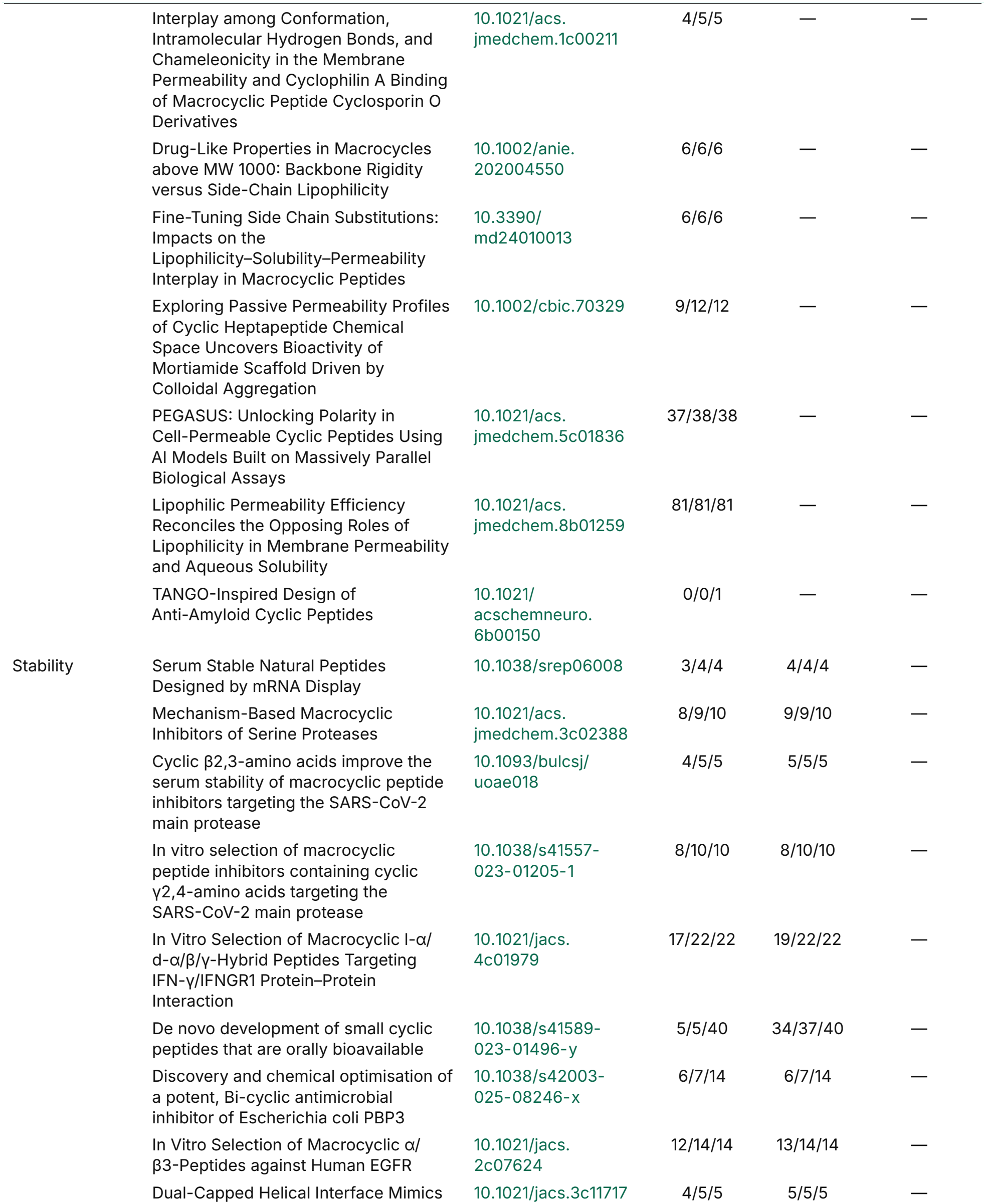
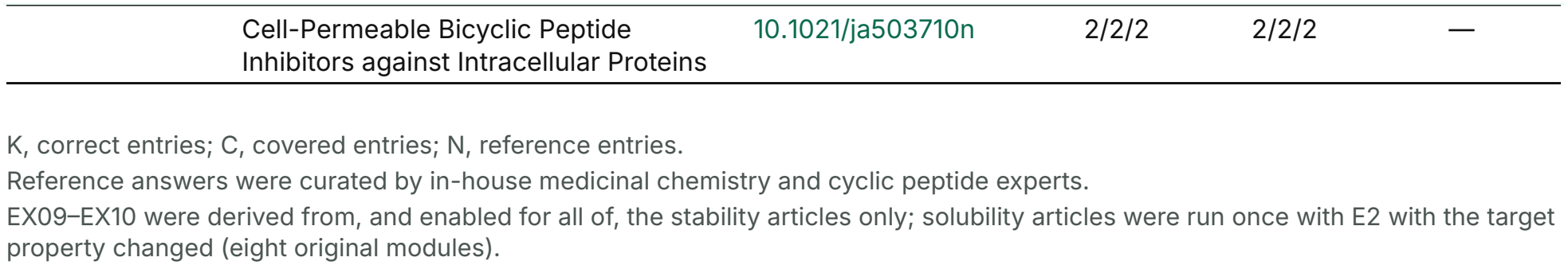
Per-article results of the extension runs.

Some articles report permeability together with another property, so a few of the extension articles are also benchmark articles and a few occur in two of the three extension sets. Results for two properties of a shared article are therefore not independent article-level tests.

### S5 Case Details

#### S5.1 Controlled Re-run of the Direction Rule: Compounds 1–3

The controlled re-run (Section 2.5 of the main text; Figure 4) used Nielsen et al., 2015, ^39^ an evaluation-set document article that the expert had not reviewed and that reports three measured compounds. The experience selector classified its evidence as “three Leu/Pro hexapeptides; linear, resin-bound and methylated final forms” and enabled EX02, EX04, EX05, EX06 and EX08 (Table S4). Both runs used E2 with identical source input and the same original figure pages and differed only in EX05. Without EX05, the model kept two candidates for each compound; with EX05, it kept only the structure that matches the reference (Table S13). For each compound, the two candidates have the same molecular formula and differ in the direction of every amide bond (RDKit canonical SMILES differ; formulas computed with RDKit ^40^). In the full pipeline runs, this article had 1 of 3 correct structures in S0–S2, 0 of 3 in S3, W1 and W2, 3 of 3 in E1, E2 and E2-all, and 1 of 3 in both baselines (Table S10).

Compound 2 is shown in Figure 4 because the sequence written in the article agrees with the complete structure drawn in the article’s SI, which makes the exclusion of the reversed candidate directly traceable. The expert-reviewed article in which the direction error was first identified (Figure 4a) is Rezai et al., 2006. ^41^

### S5.2 CycPeptMPDB Structure Errors in Wang et al., 2015: Compounds 23, 29 and 59

Wang et al., 2015^42^ is a development-set document article with 62 structure entries. Source verification changed 16 of its CycPeptMPDB entries: 15 compounds in which the Trp side chain is attached at C2 of the indole (indol-2-yl alanine) instead of C3, and one compound (compound 45) in which the N-methyl group of Leu-4 is missing (database C_36_H_48_N_6_O_7_, source C_37_H_50_N_6_O_7_). The Trp assignment follows Figure 2 of that article, which labels the residue Trp, and the complete structures in its SI, which show the 3-indolyl attachment. Table S14 gives three of the 15 Trp compounds; compound 23 is shown in Figure 5c. In each pair, the two structures have the same molecular formula and differ only in the attachment position on the indole.

**Table S13.** Candidate structures of the three compounds in the controlled re-run. The structure kept with EX05 matches the reference and was also one of the two candidates kept without EX05.

| **Compound** | **Reference sequence (N→C, cyclic)** | **Formula** | **Kept with and without EX05 (reference)** | **Kept only without EX05 (reversed connection)** |
|---|---|---|---|---|
| 1 | cyclo-[L-Leu–NMe-D-Leu–NMe-L-Leu–L-Leu–NMe-D-Leu–NMe-L-Tyr] | C<sub>43</sub>H<sub>72</sub>N<sub>6</sub>O<sub>7</sub> | N1[C@@H](CC(C)C)C(=O)N(C)[C@H](CC(C)C)C(=O)N(C)[C@@H](CC(C)C)C(=O)N[C@@H](CC(C)C)C(=O)N(C)[C@H](CC(C)C)C(=O)N(C)[C@@H](Cc2ccc(O)cc2)C1=O | CN1[C@@H](Cc2ccc(O)cc2)C(=O)N(C)[C@H](CC(C)C)C(=O)N[C@@H](CC(C)C)C(=O)N(C)[C@@H](CC(C)C)C(=O)N(C)[C@H](CC(C)C)C(=O)N[C@@H](CC(C)C)C1=O |
| 2 (Figure 4) | cyclo-[L-Leu–NMe-D-Leu–NMe-L-Leu–L-Leu–D-Pro–NMe-L-Tyr] | C<sub>41</sub>H<sub>66</sub>N<sub>6</sub>O<sub>7</sub> | N1[C@@H](CC(C)C)C(=O)N(C)[C@H](CC(C)C)C(=O)N(C)[C@@H](CC(C)C)C(=O)N[C@@H](CC(C)C)C(=O)N2[C@H](CCC2)C(=O)N(C)[C@@H](Cc2ccc(O)cc2)C1=O | CN1[C@@H](Cc2ccc(O)cc2)C(=O)N3[C@H](CCC3)C(=O)N[C@@H](CC(C)C)C(=O)N(C)[C@@H](CC(C)C)C(=O)N(C)[C@H](CC(C)C)C(=O)N[C@@H](CC(C)C)C1=O |
| 3 | cyclo-[L-Leu–D-Pro–NMe-L-Leu–L-Leu–D-Pro–NMe-L-Tyr] | C<sub>39</sub>H<sub>60</sub>N<sub>6</sub>O<sub>7</sub> | N1[C@@H](CC(C)C)C(=O)N2[C@H](CCC2)C(=O)N(C)[C@@H](CC(C)C)C(=O)N[C@@H](CC(C)C)C(=O)N2[C@H](CCC2)C(=O)N(C)[C@@H](Cc2ccc(O)cc2)C1=O | CN1[C@@H](Cc2ccc(O)cc2)C(=O)N3[C@H](CCC3)C(=O)N[C@@H](CC(C)C)C(=O)N(C)[C@@H](CC(C)C)C(=O)N4[C@H](CCC4)C(=O)N[C@@H](CC(C)C)C1=O |

**Table S14.** Database and source structures of three compounds with the Trp attachment error.

| **Compound** | **CycPeptMPDB ID** | **Formula (both)** | **Database structure (indol-2-yl)** | **Source structure (indol-3-yl, Trp)** |
|---|---|---|---|---|
| 23 (Figure 5c) | 1067 | C<sub>40</sub>H<sub>61</sub>N<sub>7</sub>O<sub>6</sub> | CC(C)C[C@@H]1NC(=O)[C@H](Cc2cc3ccccc3[nH]2)NC(=O)[C@@H]2CCCN2C(=O)[C@@H](CC(C)C)NC(=O)[C@@H](CC(C)C)NC(=O)[C@@H](CC(C)C)NC1=O | CC(C)C[C@@H]1NC(=O)[C@H](Cc2c[nH]c3ccccc23)NC(=O)[C@@H]2CCCN2C(=O)[C@@H](CC(C)C)NC(=O)[C@@H](CC(C)C)NC(=O)[C@@H](CC(C)C)NC1=O |
| 29 | 1073 | C<sub>52</sub>H<sub>53</sub>N<sub>7</sub>O<sub>6</sub> | O=C1N[C@H](Cc2ccccc2)C(=O)N[C@@H](Cc2ccccc2)C(=O)N[C@@H](Cc2ccccc2)C(=O)N2CCC[C@@H]2C(=O)N[C@@H](Cc2cc3ccccc3[nH]2)C(=O)N[C@H]1Cc1ccccc1 | O=C1N[C@H](Cc2ccccc2)C(=O)N[C@@H](Cc2ccccc2)C(=O)N[C@@H](Cc2ccccc2)C(=O)N2CCC[C@@H]2C(=O)N[C@@H](Cc2c[nH]c3ccccc23)C(=O)N[C@H]1Cc1ccccc1 |
| 59 | 1103 | C<sub>46</sub>H<sub>57</sub>N<sub>7</sub>O<sub>6</sub> | CC(C)C[C@H]1C(=O)N2CCC[C@H]2C(=O)N[C@@H](Cc2ccccc2)C(=O)N[C@@H](Cc2ccccc2)C(=O)N[C@@H](Cc2cc3ccccc3[nH]2)C(=O)N[C@@H](C(C)C)C(=O)N1C | CC(C)C[C@H]1C(=O)N2CCC[C@H]2C(=O)N[C@@H](Cc2ccccc2)C(=O)N[C@@H](Cc2ccccc2)C(=O)N[C@@H](Cc2c[nH]c3ccccc23)C(=O)N[C@@H](C(C)C)C(=O)N1C |

The other 12 compounds with the same error are compounds 24–28, 30–33, 49, 51 and 60 (CycPeptMPDB IDs 1068–1072, 1074–1077, 1093, 1095 and 1104).

### S5.3 Native-Table Article with Cleaved, Sequenced Forms

One development-set native-table article (SRC0040 in Table S1), which was also expert-reviewed, reports an isotope-coded cyclic peptide library of 1,519 structure entries (1,528 permeability entries). Its SI table gives each member in the form that was sequenced after cleavage at a Thr residue, not as the intact cyclic target; the selector classified the article as “isotope-coded lariat peptide library; native table gives the Thr-cleaved sequenced form; physical-row identity across tables” and enabled seven modules, EX02–EX08 (Table S4). The rule that addresses the cleaved form is EX02: “A precursor, protected or cleaved graph must not masquerade as the intact target. Use native_edits for source-supported changes, or reconstruct with incorporated residues.” Table S15 gives the results of all configurations. S0–S3 returned no structure for this article; W1 covered all 1,519 entries with none correct, and W2 covered all with 152 correct; E1, E2 and E2-all returned 1,519 of 1,519 correct structures.

**Table S15.** Results on the native-table article with cleaved, sequenced forms (structure N = 1,519; permeability N = 1,528).

|  |  |  | **Permeability** |  |
| **Configuration** | **Structures covered (C)** | **Structures correct (K)** | **covered (C)** | **correct (K)** |
|---|---|---|---|---|
| S0 | 0 | 0 | 1,522 | 1,519 |
| S1 | 0 | 0 | 1,525 | 1,524 |
| S2 | 0 | 0 | 1,527 | 1,527 |
| S3 | 0 | 0 | 1,528 | 1,528 |
| W1 | 1,519 | 0 | 1,528 | 1,528 |
| W2 | 1,519 | 152 | 1,528 | 1,528 |
| E1 | 1,519 | 1,519 | 1,528 | 1,528 |
| E2 | 1,519 | 1,519 | 1,528 | 1,528 |
| E2-all | 1,519 | 1,519 | 1,528 | 1,528 |
| B-Sol | 1,025 | 8 | 1,503 | 1,495 |
| B-Astra | 1,082 | 30 | 1,521 | 1,518 |

### S5.4 Corrected CycPeptMPDB Entries by Source

Table S16 gives the number of corrected entries per source article (Figure 5a); the error subclasses are shown in Figure 5b of the main text. Structure errors affected 61 entries (residue or side-chain identity 27, stereochemical configuration 24, N-methylation 9, compound mismatch 1) and value errors 62 entries (unit conversion 39, unreported value filled 17, detection limit or threshold 5, value copied across assays 1); 57 entries had structure errors only, 58 value errors only and 4 both. Of the 14 affected sources, 7 belong to the development set and 7 to the evaluation set. The record-level list, with the CycPeptMPDB record, the adopted record, the basis of each decision and its location in the source, is provided as a separate Supporting Information file (XLSX).

**Table S16.** CycPeptMPDB entries changed by source verification, per source article.

| **Source ID** | **Article** | **Set** | **Carrier** | **Structure only** | **Value only** | **Both** | **Entries** |
|---|---|---|---|---|---|---|---|
| SRC0007 | Nielsen 2014 | Evaluation | Document | 3 | 0 | 0 | 3 |
| SRC0010 | Bockus 2015b | Development | Document | 14 | 0 | 0 | 14 |
| SRC0015 | Schwochert 2015 | Development | Document | 1 | 0 | 0 | 1 |
| SRC0016 | Wang 2015 | Development | Document | 16 | 0 | 0 | 16 |
| SRC0017 | Fouché 2016 | Evaluation | Document | 1 | 0 | 0 | 1 |
| SRC0021 | Schwochert 2016 | Evaluation | Document | 6 | 0 | 0 | 6 |
| SRC0028 | Kaneda 2018 | Development | Document | 2 | 0 | 0 | 2 |
| SRC0036* | Le Roux 2020 | Evaluation | Native table | 0 | 41 | 2 | 43 |
| SRC0037* | Townsend 2020 | Development | Native table | 0 | 15 | 0 | 15 |
| SRC0039 | Golosov 2021 | Evaluation | Native table | 5 | 0 | 2 | 7 |
| SRC0041 | Lee 2021 | Development | Native table | 0 | 1 | 0 | 1 |
| SRC0045 | Saunders 2022 | Evaluation | Document | 3 | 0 | 0 | 3 |
| SRC0046 | Taechalertpaisarn 2022 | Development | Document | 6 | 0 | 0 | 6 |
| SRC0051 | Bergeron 2024 | Evaluation | Document | 0 | 1 | 0 | 1 |
| Total | 14 sources |  |  | 57 | 58 | 4 | 119 |

**Table S17.**
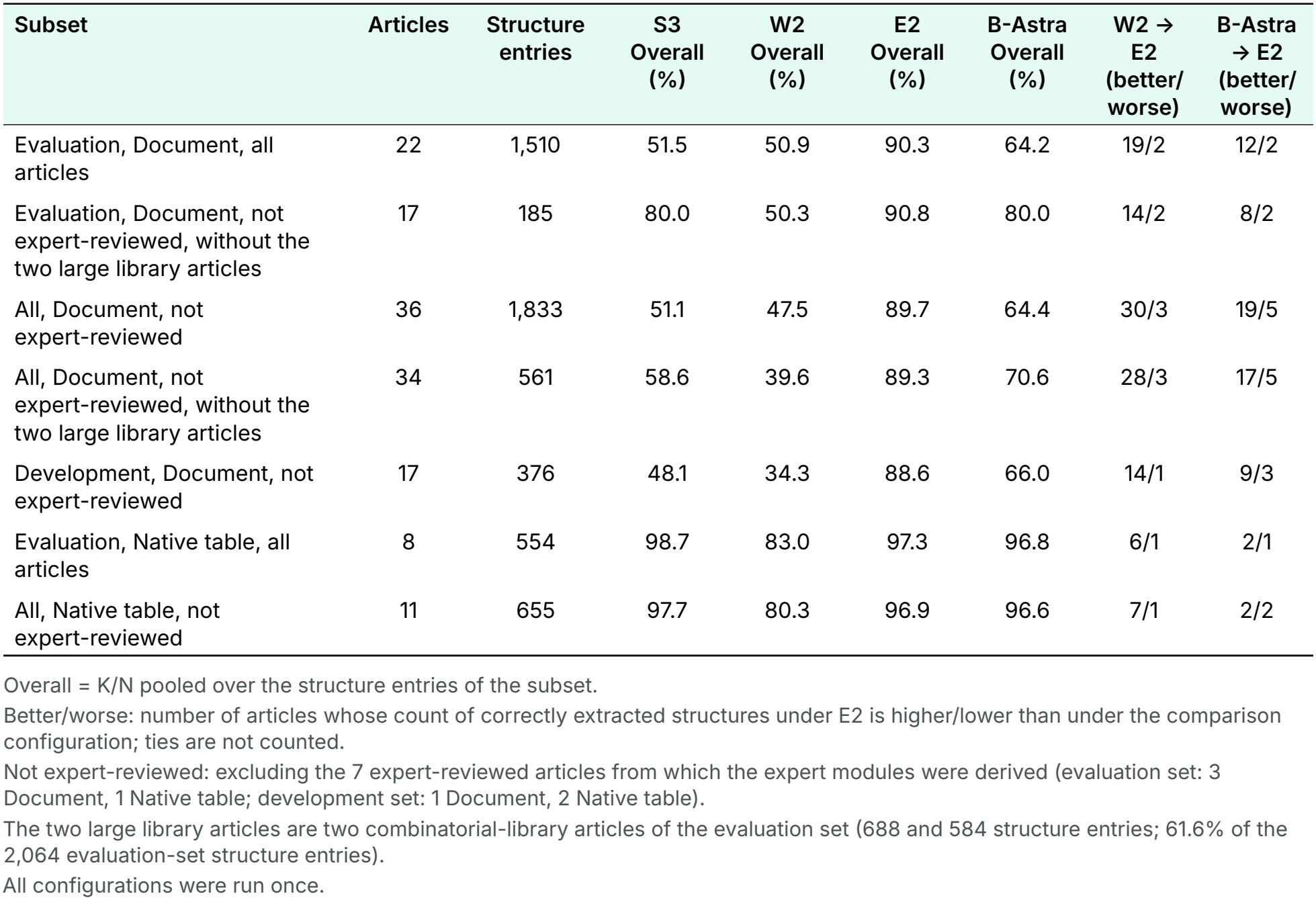
Structure accuracy by subset: robustness of the comparison.

## S6 Robustness Analyses and Limitations

The following points qualify the results in the main text. Values are for structures on the evaluation set unless stated otherwise. Table S17 gives structure accuracy on subsets of articles chosen to test whether the comparison depends on the two large library articles, on the expert-reviewed articles or on the set.

1. **Single runs.** Each configuration, the controlled re-run and each extension run were run once. Run-to-run variation was not measured.
2. **Per-article means.** With every article weighted equally, E2 has the highest value on the evaluation set, and the order E2 > B-Astra > S3 > W2 is the same as for pooled values: S0 57.6%, S1 65.3%, S2 72.0%, S3 72.6%, W1 54.6%, W2 55.7%, E1 89.8%, E2 91.4%, E2-all 83.0%, B-Sol 57.7% and B-Astra 80.2% (Table S5). On the development set, S3 62.6% and E2 88.3% (E2-all 85.1%, B-Astra 74.1%); on all 54 articles, S3 68.1% and E2 90.0% (B-Astra 77.5%). On the 22 evaluation document articles, the per-article means were 89.0% for E2, 73.9% for B-Astra, 62.8% for S3 and 50.4% for W2.
3. **The two large library articles.** Two evaluation-set document articles, both combinatorial libraries, hold 1,272 of the 2,064 evaluation-set structure entries (688 and 584 entries; 61.6%). S3 returned no structure for the 584-entry library and 607 correct structures for the other; E2 returned 456 and 687. These two articles account for 536 of the 577 additional correct structures from S3 to E2. Without them (28 articles, 792 entries, both carriers), overall accuracy was 90.66% for S3, 73.36% for W2, 95.83% for E2 and 91.04% for B-Astra. On the document articles that remain after also removing the expert-reviewed articles (17 articles, 185 entries), it was 80.0% for S3, 50.3% for W2, 90.8% for E2 and 80.0% for B-Astra (Table S17).
4. **Expert-reviewed and non-reviewed articles.** Four of the seven expert-reviewed articles belong to the evaluation set. On the 26 evaluation articles that were not reviewed (1,964 entries), accuracy rose from 63.90% (S3) to 91.80% (E2), with 60.74% for W2 and 72.35% for B-Astra. On the seven reviewed articles (4,726 entries) it rose from 63.20% to 99.39%; the four reviewed evaluation articles hold 100 entries (S3 70.00%, E2 99.00%) and the three reviewed development articles 4,626 entries (S3 63.06%, E2 99.39%), most of them in two native-table libraries (3,086 and 1,519 entries). Over all 47 non-reviewed articles, accuracy rose from 63.34% to 91.60% (W2 56.11%, B-Astra 72.87%). The seven articles were chosen to represent the structure errors that remained after S3.
5. **Development document articles.** On the 18 development document articles, E2 reached 85.89% (coverage 93.20%), against 64.48% for B-Astra, and on the 17 of them that were not expert-reviewed, 88.6% versus 66.0% (Table S17). On all 36 non-reviewed document articles, E2 reached 89.7% and B-Astra 64.4%. On the same 18 development document articles, the workflow-refinement branch lowered overall structure accuracy from 47.61% (S3) to 35.77% (W1) and 35.52% (W2) (Table S7).
6. **Native-table articles, E2 versus S3.** On the eight evaluation native-table articles, E2 had 539 correct structures and S3 547 (97.29% and 98.74% of 554). Three articles lost entries under E2 (7 of 136, 2 of 54 and 1 of 27), one gained 2 (of 234) and four were unchanged. On these four changed articles, E2 and B-Astra agreed on two (230 and 26 correct) and differed by 1 and 3 entries on the others.
7. **Articles without output.** Articles with no structure output count as fully uncovered. Over the 54 articles, 8 articles had no structure output in S0, 5 in S1, 3 in S2 and 3 in S3 (evaluation set: 5 in S0, 1 in S3); no article was without output in W1, W2, E1, E2, E2-all or either baseline.
8. **Permeability coverage.** The pipeline covers fewer permeability entries than the baselines on the development set and the full benchmark, at higher accuracy within covered entries. Development set: E2 95.03% overall (coverage 95.05%), B-Sol 96.79%, B-Astra 98.30%; all 54 articles: E2 95.18% (coverage 95.20%, accuracy within covered 99.97%), B-Sol 95.71%, B-Astra 97.48%. The largest gaps are 80 of 152 and 76 of 78 values in two development native-table articles, 48 of 57 values in a development document article and 27 of 173 values in an evaluation native-table article (Table S11). The reference includes entries outside the extraction scope, such as linear peptides; the uncovered entries were not classified by cause.
9. **Model change at the fork.** From S3 to W1 and E1, structure extraction and the central agent switched from GPT-5.6 Sol to GPT-6 Astra. W and E share this model assignment, so the W–E comparison is not affected by the switch; comparisons of either branch with S3 include it. E1 also merged building and verification into one step and passes the located evidence directly to structure extraction, so W and E differ in these workflow features as well as in the expert modules. The W–E comparison is therefore a comparison of two branches; the effect of a single rule is isolated by the controlled re-run (Section 2.5 of the main text; item 13).
10. **MinerU.Chem.** E1 → E2 changed evaluation-set structure accuracy from 91.76% to 92.15% (per article: 4 better, 1 worse). The larger effect was on development document articles (accuracy within covered 74.47% → 92.16%).
11. **Selective versus full injection.** E2-all differed from E2 in the structures of 12 document articles (Table S18). On the evaluation set, E2-all was better on 1 article and worse on 6 (pooled 90.99% versus 92.15%; per-article mean 83.0% versus 91.4%); over all 54 articles, better on 2 and worse on 10. On the development set the per-article means were 85.1% (E2-all) and 88.3% (E2). No control with randomly selected modules was run. The experience selector enables modules by model judgment; there is no fixed table from evidence type to modules.
12. **Per-article changes from S3 to E2.** On the evaluation set, E2 was better than S3 on 12 articles and worse on 8 (all 54 articles: 25 and 9); compared with W2, better on 25 and worse on 3 (all: 43 and 5); compared with B-Astra, better on 14 and worse on 3 (all: 25 and 7).
13. **Controlled re-run.** The re-run covers one article with three compounds and one rule (EX05), each condition run once.
14. **Reference answers.** The reference answers are CycPeptMPDB records corrected by source verification. Verification was triggered by disagreement between system output and database, so an entry on which the system and the database agree but both are wrong would not have been rechecked.
15. **Structure and value scored separately.** Structures and permeability values are scored as separate targets against the reference entries (Section 2.7 of the main text). The fraction of records in which both the structure and the linked value are correct is not reported, and output records that match no reference entry are not counted in K/C.
16. **Evidence blocks.** Over the 54 articles, we annotated 69 core permeability blocks and 123 core structure blocks (data tables that report the measured values and figures that draw the measured compounds). The final pipeline located all of them. It located a further 231 permeability and 253 structure blocks (300 and 376 located blocks in total), which were not individually verified; only their number is reported. Block counts are not broken down by set.
17. **Human role in development.** Changes were proposed by the model and reviewed and merged by a developer; new tools were often conceived or found by the developers. The merge decision in each round was made by developer judgment, without a numerical acceptance criterion; W1, for example, was merged although it lowered pooled development-set structure accuracy from 62.87% to 60.52% (Table S7).
18. **Extension runs.** The ten new permeability articles were run with E2 without revision. The solubility articles were run once with the eight original modules. EX09 and EX10 were derived from the first-run errors of the ten stability articles and scored on the same ten articles, enabled for all of them without selection; the stability result therefore measures adaptation to a new property, not transfer to unseen articles. For solubility and stability, only structures were scored. Reference answers for the extension articles were curated by in-house medicinal chemistry and cyclic peptide experts. Curation started from the system outputs: the experts checked each extracted record against the source article and corrected it where needed, rather than building the answers independently. Some extension articles overlap with benchmark articles or with each other (Section S4.6).
19. **Carrier of the solubility articles.** Two of the ten solubility articles supply their structures as SMILES in a table and hold 119 of the 201 scored entries; 118 of those were correct. On the other eight articles, 53 of 82 entries were correct (64.6%). The solubility result therefore rests mainly on articles with machine-readable structures.

**Table S18.** Articles whose structure results differ between E2 and E2-all (item 11).

| **Source ID** | **Set** | **Carrier** | **N** | **E2 K/C** | **E2-all K/C** | **Change in K** |
|---|---|---|---|---|---|---|
| SRC0008 | Dev | Doc | 34 | 18/26 | 7/17 | −11 |
| SRC0016 | Dev | Doc | 62 | 55/59 | 12/19 | −43 |
| SRC0018 | Dev | Doc | 12 | 0/4 | 5/9 | +5 |
| SRC0034 | Dev | Doc | 36 | 34/36 | 30/36 | −4 |
| SRC0044 | Dev | Doc | 24 | 21/21 | 20/21 | −1 |
| SRC0003 | Eval | Doc | 10 | 8/8 | 7/8 | −1 |
| SRC0007 | Eval | Doc | 4 | 3/3 | 2/2 | −1 |
| SRC0013 | Eval | Doc | 10 | 9/10 | 10/10 | +1 |
| SRC0021 | Eval | Doc | 8 | 7/7 | 4/7 | −3 |
| SRC0031 | Eval | Doc | 10 | 10/10 | 1/10 | −9 |
| SRC0049 | Eval | Doc | 584 | 456/466 | 448/463 | −8 |
| SRC0051 | Eval | Doc | 3 | 3/3 | 0/3 | −3 |

